# A colon epithelial regulatory atlas reveals candidate non-coding somatic drivers across 5224 colorectal cancer genomes

**DOI:** 10.64898/2026.12.01.770521

**Authors:** Ryan Hagan, Simon J. Furney

## Abstract

**Background:** In colorectal cancer (CRC), most somatic mutations occur outside the protein-coding genome, but few recurrent non-coding drivers have been characterised. Challenges in identifying non-coding somatic driver mutations include their relative sparsity, heterogeneous background mutation rates and lack of understanding of the functional consequences.

**Results:** Here, we integrate single-cell chromatin accessibility profiles from >95,000 colon epithelial cells with transcription factor and histone binding data to construct a candidate *cis*-regulatory element map. We combine this map with somatic mutations from 5,224 CRC whole genomes across five cohorts, extending our search genome-wide and identify significant non-coding elements overlapping the *TERT* promoter hotspot, splice regions in *TP53* and *APC,* and regulatory elements associated with genes involved in Wnt signalling and chromatin regulation. Stratifying by subtype reveals common as well as distinct regulatory patterns including significant enrichment of *TERT* mutations in *KRAS*-mutant tumours. We prioritise candidate elements according to strength of supporting evidence by integrating synteny, sequence conservation, recurrence, predicted transcription factor disruption and chromatin contacts.

**Conclusions:** Together, these results extend the catalogue of candidate non-coding driver loci in CRC and provide a cell-type specific resource for their functional prioritization.

## Background

Colorectal cancer (CRC) is a leading cause of cancer-related incidence and mortality globally, accounting for approximately 2 million cases and 900,000 deaths annually^1^. Over the past two decades, whole genome and exome studies have transformed our knowledge of CRC through the identification of recurrent driver mutations in protein-coding genes such as *APC*, *KRAS* and *BRAF,* highlighting key oncogenic pathways and enabling stratification of clinically relevant subtypes^2,3,4,5^. However, it is evident that most somatic alterations occur outside the coding genome, and the contribution of these non-coding mutations to tumour development remains poorly understood^6,7,8^.

Recent large-scale studies have utilised whole genome sequencing (WGS) to explore non-coding mutations in CRC, but relatively few recurrent non-coding drivers have been identified. In 2020, the Pan-Cancer Analysis of Whole Genomes (PCAWG) consortium reported the analysis of over 2,500 cancer genomes across 38 tumour types, identifying Telomerase Reverse Transcriptase (*TERT*) promoter mutations in several cancers, but infrequently in CRC^5^. More recently, Genomics England analysed 2,023 CRC whole genomes, including five analyses aimed at investigating features beyond the coding genome^9^. A handful of putative candidates such as recurrent focal deletions at a 17q locus involving a lincRNA and a *SOX9* regulatory element were reported in MSS primary tumours. Additional large-scale studies have generated WGS data for CRC without mining for non-coding drivers, providing considerable opportunity to explore these resources for novel candidates^10,11^.

Several challenges have hindered efforts to characterise non-coding somatic driver mutations in CRC. Non-coding DNA comprises approximately 98% of the human genome, creating a vast landscape that dilutes statistical power when testing for positive selection. This is compounded by the heterogeneity of observed somatic mutation rate across the genome, driven by local sequence context, chromatin architecture, replication timing, genome mappability and other confounding features^12,13,14^. Moreover, in contrast to coding mutations, non-coding variants exert context-dependent regulatory effects which are challenging to interpret in the absence of cell-type specific functional annotations and understanding of the consequences^15,16^. Notably, prior studies exploring non-coding CRC drivers have relied on bulk regulatory maps, potentially masking significant signals in epithelial elements.

To address the challenges and limitations associated with non-coding somatic driver discovery in CRC, we collated somatic mutations from 5,224 WGS datasets across five independent cohorts and created a colon epithelial regulatory element map to explore mutational burden at these loci. We developed background mutation rate models and performed analyses across CRC molecular subtypes to identify recurrently mutated elements with evidence of positive selection. These analyses collectively aimed to establish a framework for the discovery and functional interpretation of candidate non-coding somatic drivers in CRC, providing prioritised candidates with supporting functional information and a colon epithelial regulatory element map as a resource.

## Results

### A map of candidate *cis*-regulatory elements in colon epithelial cells

The non-coding genome contains an abundance of functional regulatory regions including promoters, enhancers and insulators, responsible for orchestrating tissue and cell type-specific gene expression. Using the ENCODE framework^17^, we constructed a map of candidate *cis*-regulatory elements (cCREs) in colon tissue through the integration of chromatin accessibility, histone modifications and transcription factor binding data. Given that colorectal cancers are predominantly adenocarcinomas and originate from epithelial cells^18^, we used single cell accessibility data as a foundation to construct our colon epithelial cCRE map. A total of 46 high-quality colon scATAC-seq fragment files from the ENCODE and HuBMAP^19^ projects were processed and integrated to identify >95,000 epithelial cells (Fig. 1a and S1a-d). Non-epithelial cell populations were removed and iterative dimensionality reduction and clustering showed successful integration of epithelial data, removal of batch effects and clustering by cell type (Fig. 1b and S1e). We confirmed expected biological signals through computation of the gene activity scores of known epithelial marker genes including *EPCAM* (general epithelial) and *MUC2* (goblet cells) (Fig. 1b and S2). Pseudo-bulk peak calling across the epithelial cell population resulted in 367,155 consensus peaks (Table S1), representing accessible regions spanning the full differentiation hierarchy of the colon epithelium including stem, transit-amplifying, absorptive, enteroendocrine and secretory cells (Fig. S3).

**Figure 1:**
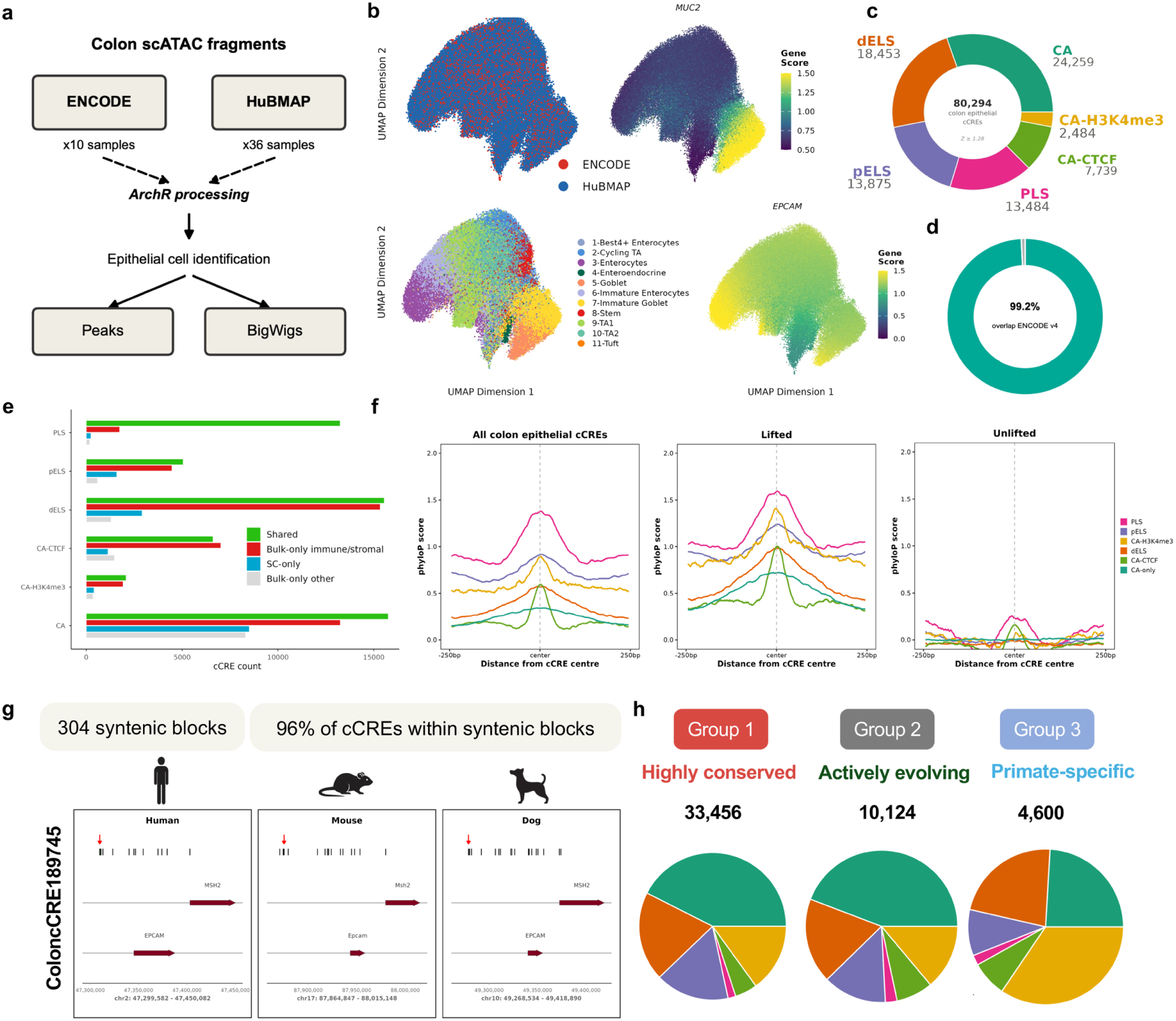
Construction of a colon epithelial regulatory element map and conservation analysis. (a) Fragment files from scATAC-seq experiments in the ENCODE and HuBMAP projects were processed in ArchR to generate a consensus epithelial peak set by cell type and individual sample bigWigs. (b) UMAPs showing integration of HuBMAP and ENCODE epithelial cells, clustering by cell type and activity scores of known goblet cell (*MUC2*) and general epithelial (*EPCAM*) marker genes. (c) Annotated colon epithelial cCREs, showing the number and relative proportion of each cCRE category. (d) Overlap between colon epithelial cCREs and ENCODE V4 cCREs. (e) Comparison of the single cell-derived epithelial cCREs with bulk-derived cCREs and non-epithelial peaks from scATAC-seq datasets. (f) Analysis of 241-way phyloP score in cCRE categories, across all cCREs and in those lifted or not lifted over to the mouse and dog genomes. (g) Results from synteny analysis between human, mouse and dog genomes and an example of a lifted dELS element (ColoncCRE189745) located within a shared syntenic block. (h) Categorization of cCREs into Zoonomia groups 1, 2 and 3 based on the proportion of bases aligning to 240 other mammalian species.

Consensus epithelial peaks were integrated with high-quality colon ChIP-seq data from ENCODE to generate 80,294 total cCREs (Table S2), classified by chromatin state and distance to gene transcription start sites (TSSs) (Fig. 1c and S4). Proximal and distal enhancer like signatures made up the largest proportion of annotated regulatory elements (pELS n=13,875; dELS n=18,453), followed by highly accessible regions lacking histone or CTCF support (CA-only n=24,259). The remaining cCREs were classified as promoter like signatures (PLS, n=13,484) and highly accessible regions bound by CTCF (CA-CTCF, n=7,739) or by H3K4me3 and located further than 2 kb from a TSS (CA-H3K4me3, n=2,484). Comparison with the latest version of bulk-derived pan-tissue cCREs from the ENCODE registry (n=2,348,854) showed that only 624 colon epithelial cCREs did not overlap an existing element in the registry (Fig. 1d). To assess the resolution gained from single cell profiling, we compared epithelial cCREs to those derived from bulk colon accessibility data (n=120,021; Table S3), identifying 65,514 (82%) with overlap. A majority of bulk-specific cCREs overlapped stromal and immune cell peaks (Fig. 1e), consistent with their absence from the epithelial cCRE map and demonstrating the importance of single cell resolution for capturing cell type specific regulatory elements.

### Evolutionary sequence conservation analysis identifies functionally constrained colon epithelial cCREs

Next, we aimed to identify functionally constrained colon epithelial cCREs through evolutionary sequence conservation and synteny analysis. Cross-species alignment revealed a range of conservation across cCREs, with 49,385 elements (61%) showing ≥50% alignment in both mouse and dog genomes and 14,960 (18.6%) meeting a stricter threshold of ≥90% identity in both species (Fig. 1f). Synteny analysis between the human, mouse and dog genomes identified 304 syntenic blocks, spanning 2729.8 Mb and containing 76,882 cCREs, confirming broad conservation of genomic neighbourhoods in addition to local sequence (Fig. 1g). Comparison of evolutionary sequence conservation across 240 non-human mammals using Zoonomia 241-way phyloP scores^20,21^ showed that PLS elements had the highest mean conservation. The 30,909 cCREs with <50% sequence alignment to both the mouse and dog genomes had significantly lower phyloP scores across 240 mammals in all categories compared with cCREs aligning ≥50%. Further characterization was conducted using Zoonomia’s reference-free alignment, classifying cCREs by the number of mammalian genomes that aligned to ≥90% (N_1_) or ≤10% (N_2_) of their nucleotides^22^ (Fig. 1h). Group 1 (G1; n=20,133) cCREs are highly conserved, aligning to most mammalian genomes and have the highest average phyloP scores across all cCRE categories (Fig. S5). Group 2 (G2; n=34,339) cCREs are defined as actively evolving with ≥90% of bases aligning primarily to primate genomes and ≤10% of bases aligning in fewer than half of all mammalian genomes. Group 3 (G3; n=5,642) cCREs are primate-specific, with most bases failing to align to genomes beyond the primate lineage.

GO enrichment analysis of G1 cCREs revealed enrichment for transcriptional regulatory processes, including regulation of transcription from RNA polymerase II promoter (BH-adjusted *P* = 2.71×10^−119^), positive regulation of RNA biosynthetic process (BH-adjusted *P* = 3.14×10^−97^) and positive regulation of gene expression (BH-adjusted *P* = 7.06×10^−95^) (Fig. S6; Table S4a). G2 cCREs were enriched for metabolic and transport-related pathways with small molecule metabolic process (BH-adjusted *P* = 1.29×10^−14^) and transport (BH-adjusted *P* = 4.91×10^−13^) among the top significant results (Fig. S6; Table S4b). Consistent with the results reported by Zoonomia, G3 cCREs were located near genes involved in processes associated with immune defence and environmental sensing such as antigen processing and presentation via MHC class I (BH-adjusted *P* = 2.56×10^−23^), negative regulation of transposon integration (BH-adjusted *P* = 2.41×10^−14^) and detection of chemical stimulus involved in sensory perception (BH-adjusted *P* = 9.92×10^−14^) (Fig. S6; Table S4c). Together, these analyses enabled stratification of colon epithelial cCREs by evolutionary constraint, providing a framework to prioritise functionally relevant elements in colorectal cancer. To support further exploration and interpretation, these annotated cCREs are available through the Colon Epithelial Regulatory Atlas (CERA; https://cera-explorer.shinyapps.io/cera).

### Integrated discovery of significantly mutated regulatory elements in thousands of non-hypermutated MSS tumours

Having generated a map of the functional regulatory landscape in colon epithelial cells, we sought to investigate if these elements harboured evidence of positive selection in CRC. To address this, small somatic mutations were collated from whole genome sequencing experiments performed in CRC patients across five independent cohorts: Genomics England^9^, Hartwig Medical Foundation^23^, Mutographs^10^, ICGC^24^ and Nunes et al^11^ (Fig. 2a). Filtering to exclude low-quality variants and those with high population frequencies (≥1%) in the gnomAD database resulted in a total of 364,108,162 small somatic variants from 5,224 samples (5,217 donors) across the five cohorts. 4,359 were characterised as MSS and 825 as MSI, with oncogenic *BRAF* mutations identified in 799 (15.3%), while 2,232 (42.7%) harboured oncogenic *KRAS* mutations. To perform integrated multi-cohort subtype-level analysis of non-coding somatic variants, we aggregated mutations across samples according to microsatellite instability, *BRAF* and *KRAS* mutations and hypermutation status (Fig. 2b-d).

**Figure 2:**
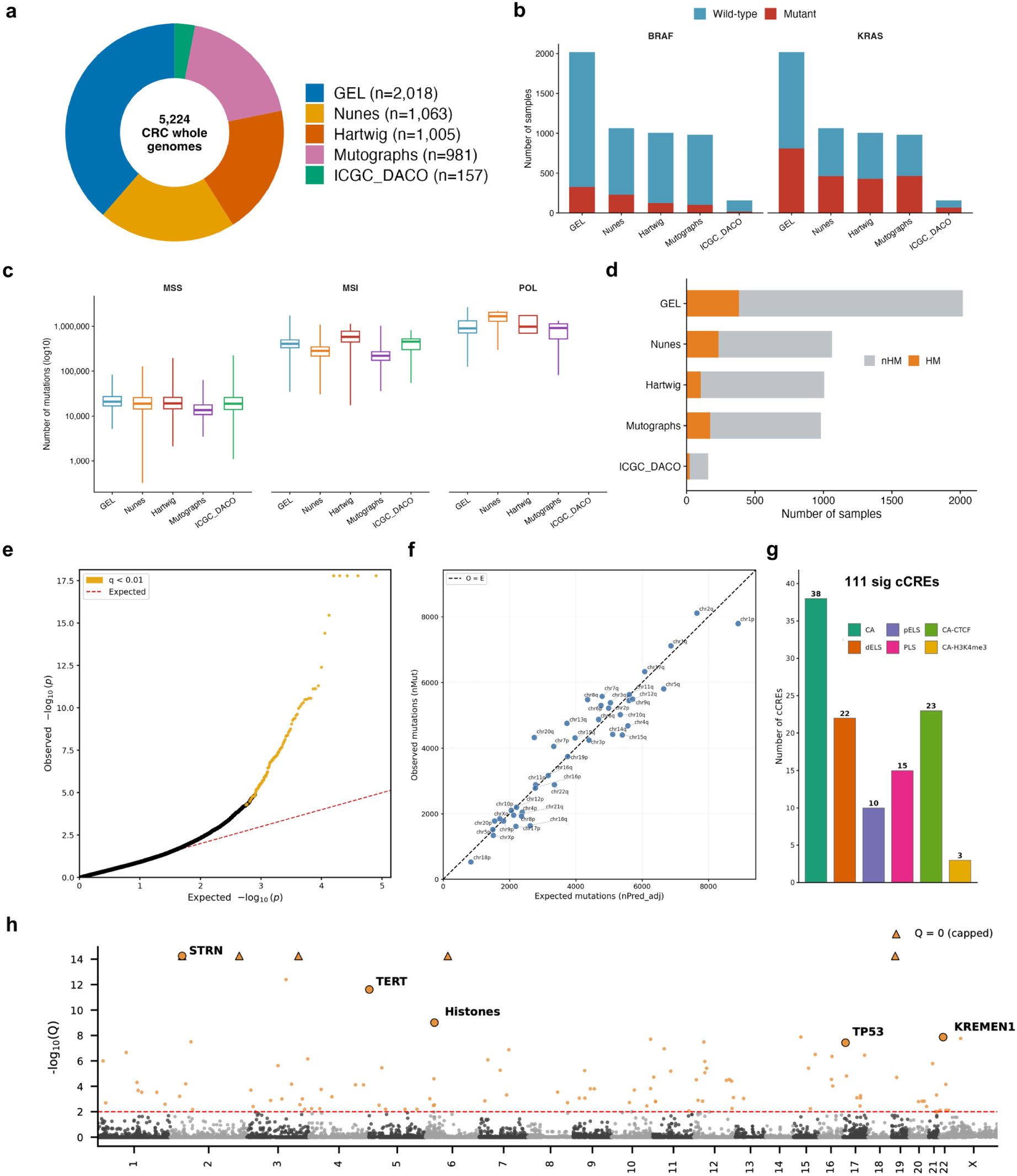
Cohort characteristics and discovery of significantly mutated colon epithelial cCREs. (a) Composition of the CRC tumour genomes cohorts used in this study including 2,018 from Genomics England, 1,063 from Nunes et al, 1,005 from the Hartwig Medical Foundation, 981 from Mutographs and 157 from ICGC. (b) The number of samples with wild-type or mutant BRAF (left) or KRAS (right), stratified by cohort. (c) Somatic mutations (log10) per tumour across MSS, MSI and POL subtypes in each cohort. (d) Number of hypermutated (HM) and non-hypermutated (nHM) samples per cohort. (e) Q-Q plot of observed versus expected *p* values from DriverPower significance tests. Orange points show cCREs with *q* < 0.01. Red dashed line shows the expected distribution under the null. (f) Observed versus expected mutation counts (nMut vs. nPred_adj) in non-acrocentric chromosome arms. Dashed line shows observed = expected. (g) The number of significant cCREs (n=111, *q* < 0.01) split by category: CA, chromatin accessible; dELS, distal enhancer-like signature; pELS, proximal enhancer-like signature; PLS, promoter-like signature; CA-CTCF, chromatin accessible with CTCF binding; CA-H3K4me3, chromatin accessible with H3K4me3 signal. (h) Manhattan plot of the distribution of significant cCREs across the genome. Dashed red line shows the significance cutoff (0.01). Triangles show elements with lowest q values (*q* = 0), capped for visualisation. Elements associated with genes of interest are labelled. *MSS, microsatellite stable; MSI, microsatellite instability; POL, POLE/POLD1-mutant; cCRE, candidate cis-regulatory element*.

To determine if cCREs were more frequently mutated than expected in MSS non-hypermutated (nHM) tumours (n=4,344) across cohorts, background mutation rate models (BMRs) were trained with genome-wide non-coding 1kb bins on non-acrocentric chromosome arms. 174 features were utilised to account for covariates of mutation rate including replication timing, nucleotide context and epigenomic signals (Table S5). Across the BMR models, these features explained ∼64% of variance in somatic mutation rate (Pearson’s r *∼* 0.80) (Table S6). Trained models were subsequently used to test cCREs in held-out chromosome arms and comparison of observed versus expected mutations at arm-level were highly concordant (Fig. 2f). In addition, quantile-quantile plots showed no global inflation of low *p*-values, indicating well-calibrated background estimates (Fig. 2e). Of the 79,500 cCREs located within the callable genome, 111 (0.14%) were significantly mutated above the BMR after accounting for local mutation rate (*q* < 0.01), including 38× CA, 15× PLS, 10× pELS, 22× dELS, 3× CA-H3K4me3 and 23× CA-CTCF elements (Fig. 2g; Table S7). 63 overlapped non-coding portions of protein-coding genes and 48 were intergenic, consisting of 30 within annotated lncRNAs and 18 other distal elements with closest protein-coding genes ranging from 59bp to 2.3Mb. Most significantly mutated cCREs fell within regions syntenic between the human, mouse and dog genomes and analysis of evolutionary sequence conservation showed no significant enrichment of any conservation group with 31 classified as G1, 45 as G2 and 11 as G3 elements.

The most significantly mutated cCREs (Table 1) had diverse genomic contexts and patterns of recurrence, represented across multiple independent cohorts (Fig. S7). ColoncCRE171530, an intronic pELS within *KANK2*, had recurrent variants at chr19:11196899 (G>T, n=81) across four cohorts. ColoncCRE187813, annotated as a PLS overlapping *STRN*, showed recurrence at two positions with the dominant variant (chr2:36966736, T>G, n=7) also found in four cohorts. ColoncCRE206706, a distal enhancer located approximately 10 kb from *TNS1* showed multi-allelic recurrence at chr2:217789369 (A>C, n=92; A>G, n=14; A>T, n=10), represented by mutations from all five cohorts. ColoncCRE252690 and ColoncCRE302362 were both annotated as intergenic, CTCF-bound elements. ColoncCRE252690 had recurrent mutations at chr3:165185922 (T>G; n=65), found in all five cohorts, while ColoncCRE302362 had recurrence at chr6:72412392 (T>G; n=61).

**Table 1:** The top 20 significantly mutated cCREs in non-hypermutated MSS tumours includes elements overlapping genes implicated in actin/ cytoskeleton, Wnt signalling, chromatin architecture and the TERT promoter hotspot.

| **cCRE ID** | **nMut** | **Annotation** | **Conservation** | **Raw q** | **Closest genes (bp)** | **Relevance** |
|---|---|---|---|---|---|---|
| ColoncCRE171530 | 89 | pELS | N/A | 0.0 | KANK2(0) | Actin / cytoskeleton dynamics |
| ColoncCRE187813 | 159 | PLS | N/A | 0.0 | STRN(0) | Linked to Wnt signalling and regulation of proliferation |
| ColoncCRE206706 | 144 | dELS, CTCF-bound | N/A | 0.0 | TNS1(9960) | Actin / cytoskeleton, TGFβ signalling |
| ColoncCRE252690 | 101 | CA-CTCF | G1 | 0.0 | SLITRK3(546) | N/A |
| ColoncCRE302362 | 345 | CA-CTCF | G1 | 0.0 | ENSG00000295177(1432) | N/A |
| ColoncCRE248901 | 80 | CA-CTCF | G2 | 4.03×10<sup>-13</sup> | CHST13(1437) | N/A |
| ColoncCRE274100 | 49 | CA | G2 | 2.43×10<sup>-12</sup> | TERT | Oncogenic promoter mutations in many malignancies including CRC |
| ColoncCRE295303 | 54 | PLS | G3 | 9.75×10<sup>-10</sup> | ENSG00000305786(0);H3C12(0);H2AC17(0);H2BC17(0) | Chromatin organization |
| ColoncCRE229359 | 38 | CA | G2 | 1.35×10<sup>-08</sup> | KREMEN1(0) | Regulation of Wnt signalling |
| ColoncCRE114878 | 37 | dELS | G1 | 1.35×10<sup>-08</sup> | ENSG00000260170(0);SQOR(0) | Metabolic |
| ColoncCRE361809 | 66 | CA | G3 | 1.74×10<sup>-08</sup> | CFAP47(0) | N/A |
| ColoncCRE53462 | 81 | pELS | G2 | 2.01×10<sup>-08</sup> | DHX32(0);ENSG00000301878(0) | RNA helicase, reported to promote angiogenesis in CRC |
| ColoncCRE191249 | 52 | CA-CTCF | G2 | 3.21×10<sup>-08</sup> | LINC01805(0) | N/A |
| ColoncCRE78775 | 63 | pELS, CTCF-bound | G2 | 3.32×10<sup>-08</sup> | DDX11(0) | DNA helicase, DNA replication and repair |
| ColoncCRE142112 | 41 | PLS, CTCF-bound | G1 | 3.73×10<sup>-08</sup> | TP53(0);WRAP53(0) | Tumour suppressor, frequently mutated in CRC |
| ColoncCRE59656 | 42 | CA | N/A | 1.14×10<sup>-07</sup> | PDHX(0) | Metabolic |
| ColoncCRE322118 | 44 | CA | G2 | 1.34×10<sup>-07</sup> | CYP3A7-CYP3A51P(0);CYP3A7(0) | Metabolic |
| ColoncCRE18188 | 42 | CA | G3 | 2.21×10<sup>-07</sup> | ENSG00000307222(0) | N/A |
| ColoncCRE123147 | 44 | PLS | N/A | 3.15×10<sup>-07</sup> | IQGAP1(0) | Actin / cytoskeleton, Wnt signalling |
| ColoncCRE154934 | 37 | CA | G1 | 3.62×10<sup>-07</sup> | LINC00511(0) | Oncogene in various cancers |

A G2 colon epithelial cCRE (ColoncCRE274100) overlapping the telomerase reverse transcriptase (*TERT)* promoter was also identified among the top significant hits (*q* = 2.4×10^−12^) with 49 somatic mutations across 49 patients (Fig. 3a). The C228T and C250T variants which have been previously reported as prominent non-coding drivers in different cancer types^25,26,5^ were found in 35 patients in four of the five cohorts, consistent with their reported frequency of ∼1% in CRC. Analysis of transcription factor binding disruption confirmed increased predicted binding of ETS family TFs including GABPA (Table S8), in line with their reported mechanism of driving aberrant *TERT* gene expression. A second prominent hit within a highly conserved G1 promoter-like element (ColoncCRE142112, *q* = 3.7×10^−08^), comprised of 34 mutations in a 5bp cluster at the intron 1 splice donor site of *TP53* with representation from patients in each of the five cohorts and recurrence at chr17:7687372 (C>T), chr17:7687374 (T>A), chr17:7687375 (A>G) and chr17:7687376 (C>A; C>T; C>G) (Fig. 3b). Interestingly, these mutations were mutually exclusive with coding *TP53* mutations (Fisher’s exact test; *p* = 9.83×10^−15^). Analysis of matched expression data from the Nunes cohort found significantly reduced *TP53* expression in patients with these splice-site mutations compared to wild-type tumours (median TPM = 19.97 vs 97.87; Wilcoxon rank-sum test, *P* = 1.15×10^−3^, n=4; Fig. S8a; Table S9). Copy number analysis showed loss of heterozygosity (LOH) at *TP53* in 3 carriers, consistent with second-hit biallelic inactivation (Fig. S8b). Reduced expression was also observed in the patient without LOH, suggesting a significant contribution from the splice-site mutation independent of copy number status.

**Figure 3:**
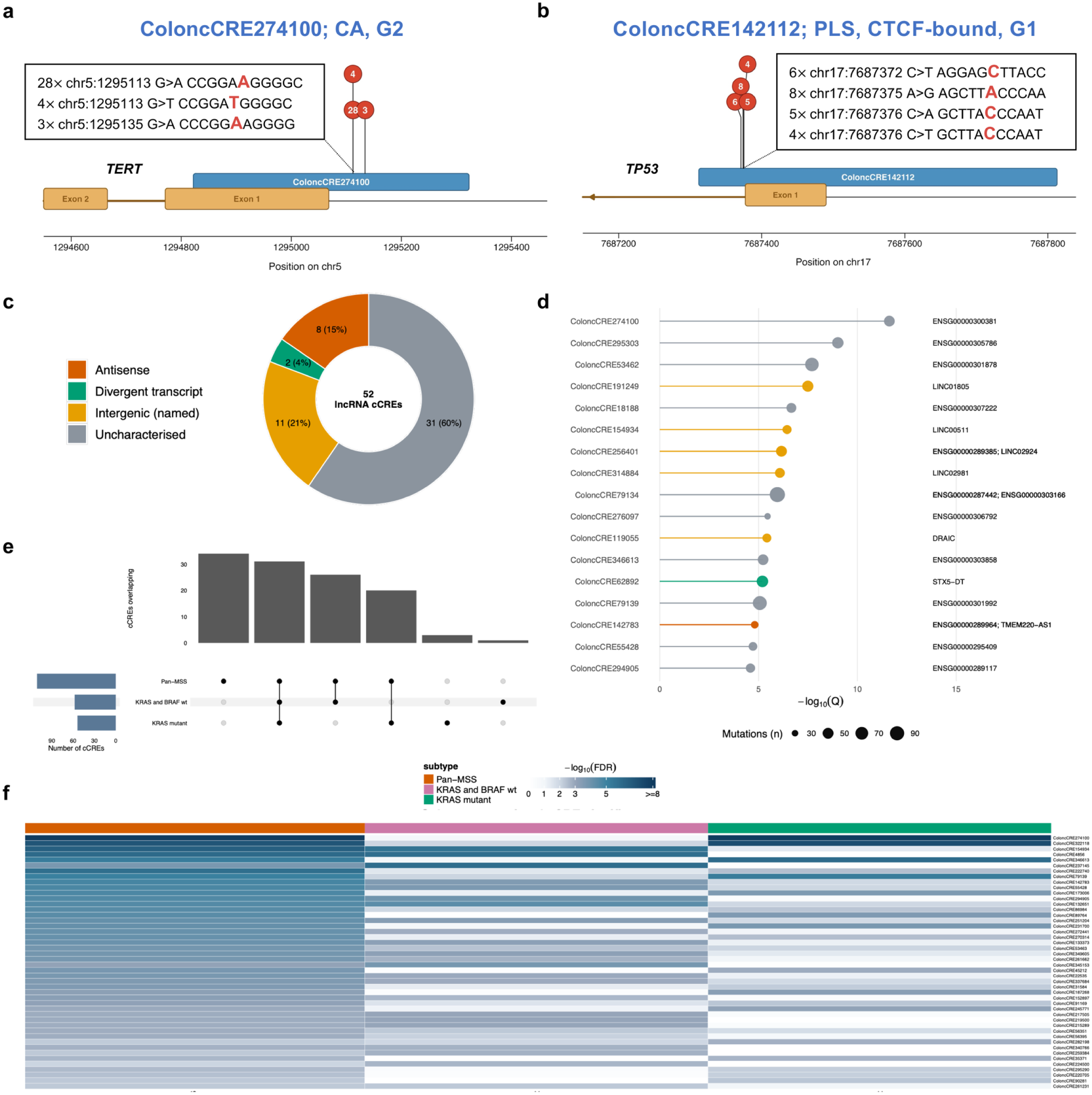
The landscape of significant cCREs in MSS nHM tumours. (a) Recurrent mutations within ColoncCRE274100 at the *TERT* promoter hotspot. Local sequence context is shown, with mutated bases highlighted in red. (b) Recurrent mutations within ColoncCRE142112, overlapping a splice donor region of *TP53* exon 1. Local sequence context is shown, with mutated bases highlighted in red. (c) Classification of significant cCREs overlapping long non-coding RNA (lncRNA) loci; antisense (n=8), divergent transcript (n=2), intergenic (named) (n=11) and uncharacterised (n=25). (d) Significance and number of mutations in the most significantly mutated cCREs overlapping lncRNAs, coloured by lncRNA category. Closest gene/lncRNA assignments are shown on the right. (e) Upset plot showing the number of significant cCREs shared between or unique to pan-MSS, *KRAS* and *BRAF* wild-type and *KRAS*-mutant tumours. (f) Heatmap of the significance of subtype-specific cCREs across the three molecular subtypes.

In the context of Wnt signalling, a G2 annotated CA cCRE (ColoncCRE229359, *q* = 1.3×10^−8^) overlapping the *KREMEN1* locus, encoding a regulator of Wnt/β-catenin signalling^27^, showed strong recurrence of C>T variants at chr22:29126791 (n=31, four cohorts). A G1 distal enhancer element overlapping *RNF43* (ColoncCRE152584, *q* = 3.6×10^−3^) had 29 mutations across 28 patients including 9 within a 14bp window (chr17:58391601-58391615) and 9 within a separate 50bp window (chr17:58391690-58391740), each represented by mutations from four cohorts. As coding *RNF43* mutations are known to be mutually exclusive with *APC* mutations^28^, we assessed whether the non-coding mutations identified in ColoncCRE152584 exhibited the same pattern. In contrast to coding mutations in *RNF43*, non-coding mutations were not mutually exclusive with *APC* mutations but all patients with non-coding *RNF43* mutations lacked coding mutations in the same gene.

Among the remaining significant cCREs, three were found within the 6p22 histone gene cluster locus including ColoncCRE295303 (*q* = 9.8×10^−10^), a G2 annotated PLS element upstream of *H3C12*, *H2AC17* and *H2BC17* harbouring 54 mutations across 54 patients with recurrence at chr6:27893345 in all five cohorts and strong predicted loss of affinity for ETS family TFs. Two proximal enhancer elements overlapped linker histone genes *H1-4* and *H1-5* (ColoncCRE294905, G2, *q* = 2.6×10^−5^; ColoncCRE295290, G3, *q* = 3×10^−3^), both located within the broader HIST1 locus. Three further significant cCREs overlapped genes involved in chromatin regulation, including distal enhancers overlapping the histone demethylase *KDM2B* (ColoncCRE89764, *q* = 4×10^−5^) and the histone acetyltransferase *KAT2B* (ColoncCRE237907, *q* = 4×10^−3^). In addition, a significant G2 annotated CTCF-bound element overlapping the Polycomb group member *L3MBTL1* (ColoncCRE217505, *q* = 1.5×10^−3^) was identified, collectively suggesting that non-coding somatic mutations may be involved in the dysregulation of chromatin in MSS CRCs.

### Recurrently mutated cCREs identified in long non-coding RNAs

We identified 46 significant cCREs overlapping GENCODE-annotated lncRNA loci, including 8 antisense to known protein coding genes, 2 divergent transcript lncRNAs, 11 intergenic lncRNAs with gene symbols and 25 mapping to uncharacterised lncRNAs (Fig. 3c,d). Several significant cCREs mapped to lncRNAs previously implicated in oncogenic processes including *DRAIC*^29^, *TBX3-AS1*^30^*, C12orf75*^31^ and *USP2-AS1*^32^. A particularly interesting candidate (ColoncCRE154934, *q* = 3.62×10^−7^) overlapped *LINC00511*, a lncRNA considered oncogenic in several cancers^33^, with 34 mutations across 34 patients, corroborating previous reports implicating this locus as a site of non-coding regulatory disruption in CRC^9^.

### Stratification of CRCs by oncogenic mutation status reveals shared and subtype-specific mutational enrichment of cCREs

To determine whether significantly mutated cCREs were enriched in specific CRC subtypes, MSS nHM tumours were stratified into *BRAF* and *KRAS* wild-type (*n=2,007*) and *KRAS* mutant (*n=2,015*) groups and used to fit independent background models (Fig. S9 and Table S6). Of the 111 significantly enriched cCREs from the pan-MSS analysis, 77 were recovered in at least one of the subtypes at *q* < 0.01 (Fig. 3e). 31 were significant in both subtypes including cCREs overlapping *TP53*, the histone gene cluster and *KREMEN1,* indicating a shared regulatory network in MSS CRCs independent of *KRAS* status. 16 subtype-specific cCREs were identified in *KRAS/BRAF* wild-type tumours (Table S10), mapping near genes associated with proliferation and invasion in CRC including *KIFC3*^34^*, IQSEC1*^35^*, POFUT1*^36^ and *LMO1*^37^. 13 cCREs were significant only in the *KRAS*-mutant tumours (Table S11) including enhancer-like elements overlapping *KDM2B* and the lncRNA *RMRP,* previously reported to promote CRC growth by suppressing p53 activity^38^. Notably, ColoncCRE274100 (TERT) was the most significant result identified (*q* < 1×10^−16^) with 26 hotspot mutations, compared to 5 mutations in *KRAS/BRAF* wild-type tumours (*q* = 0.16). The difference in mutation frequency between subtypes was also statistically significant (26/2,015 vs. 5/2,007; OR = 5.23, 95% CI 1.97–17.48; Fisher’s exact test, *P* = 1.8×10⁻⁴), indicating this mechanism of *TERT* promoter activation is enriched in *KRAS*-mutant MSS CRCs.

### Non-coding driver mutations in *BRAF*-mutant and microsatellite unstable CRCs

We performed candidate non-coding somatic driver analysis in two additional subtypes, MSS *BRAF* mutant (n=291) and MSI (n= 825), each presenting distinct analytical challenges. *BRAF* mutant tumours represented a significantly smaller test space and fewer mutations, limiting the ability to fit a BMR model comparable to the other MSS subtypes (Table S6). A total of 5 cCREs were identified as significantly mutated above the background (*q* < 0.01), all previously captured in the pan-MSS analysis. Conversely, MSI tumours provided sufficient mutations but capturing enriched mutational burden above the highly mutated background in MSI tumours is a known challenge^39,40^. We therefore applied additional features to account for sequence contexts likely to harbour MSI-driven mutations. Model performance was comparable to the MSS analysis (Pearson’s r ∼ 0.70) (Table S6) and Q-Q plot showed no global inflation, consistent with a conservative background model. 1,065 cCREs were identified as significantly mutated above the BMR in MSI tumours (Table S12), of which 800 (75.1%) were annotated to a Zoonomia conservation group (234× G1, 487× G2, 79× G3). Most were classified as CA (36.8%) or dELS (23.8%) elements, with smaller proportions of pELS (15.3%) and PLS (11.9%) elements. Only 5 significant MSI cCREs were also found in the pan-MSS analysis, indicating a largely distinct regulatory landscape between MSI and MSS tumours. Consistent with the known mutational landscape of MSI tumours, recurrent mutations in significant cCREs were concentrated within homopolymer tracts or short tandem repeats^41^. Several overlapped genes with established roles in DNA mismatch repair and homologous recombination / DNA damage response, including *MSH3* (ColoncCRE279932, G2, PLS, *q* = 2.39×10^−5^), *RAD51B* (ColoncCRE105219, dELS, *q* = 5.3×10^−4^), *RAD52* (ColoncCRE74496, G2, PLS, *q* = 2.75×10^−4^) and *BRCA1* (ColoncCRE149179, G2, pELS, *q* = 1.33×10^−5^).

### Exploration of candidate non-coding drivers beyond cCREs

Colon epithelial cCREs represent only a subset of the non-coding genome (∼1.3%), so we next extended our analysis genome-wide to (i) identify additional recurrent candidate non-coding drivers outside annotated regulatory elements and (ii) quantify how much of the genome-wide signal is captured using the cCRE map. Initially, a genome-wide analysis including coding regions was performed to validate the method as a tool for characterising driver mutations in well-established CRC driver genes. 1 kb bins with classical coding driver mutations were identified as top hits in genes including *KRAS*, *BRAF*, *TP53, APC, SMAD4 and PIK3CA* (Fig. 4a; Table S13).

**Figure 4:**
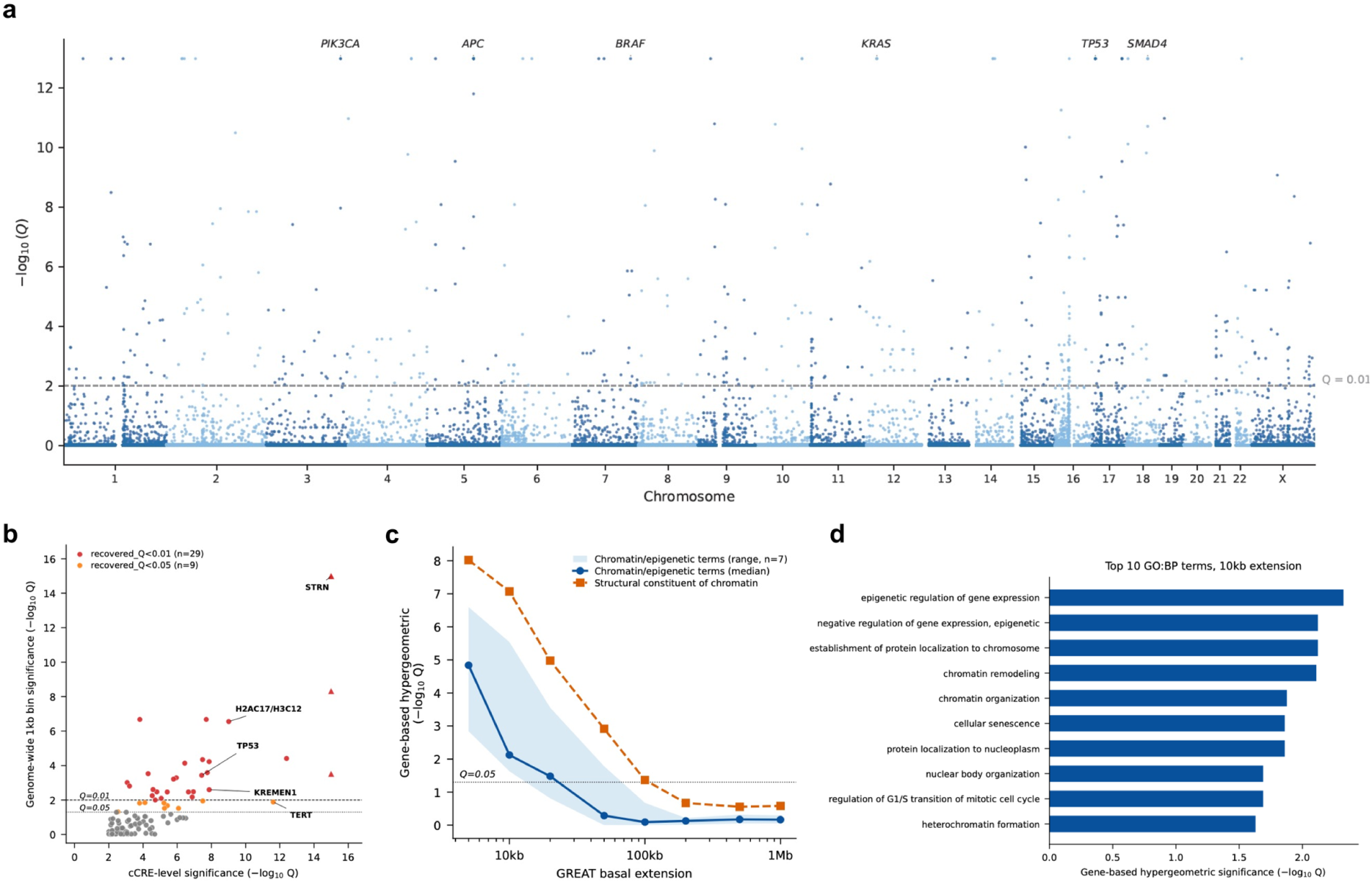
Genome-wide analysis of coding and non-coding 1kb bins. (a) Manhattan plot showing the genome-wide analysis of 1 kb elements. Dashed line shows the significance threshold (q < 0.01). Selected well-established CRC driver genes are labelled. (b) Comparison of significance at the cCRE level (x-axis) and genome-wide 1 kb bins (y-axis) showing elements recovered in both analyses (*q* < 0.01, n=29, red; *q* < 0.05, n=9, orange. Selected genes are labelled. (c) Hypergeometric enrichment of chromatin and epigenetic-related GO terms from GREAT analysis across different basal extensions (5 kb – 1 Mb). Dashed line shows significance threshold (*q* < 0.05). (d) Top 10 enriched GO Biological process terms for genes associated with significant elements at a 10 kb basal extension, ranked by significance.

CDS sequence was excluded and analysis of the callable non-coding genome in MSS nHM tumours resulted in 447 significant 1kb bins (Table S14) from ∼2.8 million tested (0.02%). Of the 111 significant pan-MSS cCREs, 29 (26.1%) were recovered genome-wide at *q* < 0.01 with a further 9 at *q* < 0.05, including bins overlapping *TERT*, *TP53*, the histone cluster and *KREMEN1* (Fig. 4b, Table S15). Among the top hits recovered exclusively in the genome-wide analysis were 2 *APC* splice sites; a non-canonical variant 8bp upstream of the exon 9 acceptor site (1kbBin2192603, *q* = 0) and a region spanning the canonical splice donor and acceptor sites of exon 12 with recurrence at both splice junctions (1kbBin2192615, *q* = 6.28 ×10^−9^). Significant bins associated with three adjacent *TP53* splice site regions were also identified, spanning exons 5 – 8 with recurrent mutations at canonical splice donor and acceptor sites (1kbBin1072532, *q* = 0; 1kbBin1072534, *q* = 0; 1kbBin1072533, *q* = 3.33 ×10^−16^). Recurrent mutations within these bins were mutually exclusive with corresponding coding mutations (Fisher’s exact test, Table S16), consistent with splice-site disruption as a positively selected mechanism of tumour suppressor inactivation in MSS CRC.

The remaining significant bins spanned diverse genomic contexts with most located within protein-coding gene bodies or lncRNAs. A subset mapped to genes with established roles in cell adhesion and actin/cytoskeleton organisation (*EVL*, *ARHGAP10*), extracellular matrix remodelling (*COL14A1*), Wnt signalling (*AMER2*, *ZNRF3*) and chromatin regulation (*KMT2C*, *KDM7A, CABIN1),* consistent with pathway involvement identified at the cCRE-level. Subtype-level analysis recovered 260 pan-MSS bins, including shared *APC* and *TP53* splice regions identified in both KRAS/BRAF wild-type and *KRAS*-mutant tumours. A subtype-specific bin overlapping the *TERT* promoter was independently recovered in *KRAS*-mutant tumours, consistent with enrichment found at the cCRE-level (Tables S17 and S18).

To test whether signals were enriched beyond individual loci, we performed GREAT enrichment analysis on the broader set of significant 1 kb bins *(n = 987, q < 0.1)* across a range of basal extensions (5kb – 1Mb). Chromatin organisation and nucleosome-associated terms showed the strongest and most consistent enrichment across short-range extensions (5-20 kb) with structural chromatin terms remaining significant after hypergeometric testing up to 100 kb, indicating a proximal regulatory association (Fig. 4c). At 10 kb (Fig. 4d), this signal was driven by 26 distinct bins across 12 chromosomes, including the histone cluster and chromatin regulators (*ARID4A*, *HDAC9*, *EZH2*), reinforcing an epigenetic dysregulation theme in pan-MSS CRC.

### Prioritization of candidate non-coding CRC drivers

Having identified distinct non-coding somatic mutation patterns across CRCs, we asked whether significant elements had additional evidence supporting regulatory function (Supplementary Result 1). Each of the 111 significant pan-MSS cCREs were scored by integrating synteny, evolutionary sequence conservation, recurrence, predicted motif disruption, chromatin contacts and association with established cancer genes, and assigned to one of four tiers (Fig. 5 and Table S22). ColoncCRE274100 (*TERT*) and ColoncCRE142112 (*TP53*) met Tier 1a criteria, supported by independent experimental and expression-based evidence. 10 cCREs met Tier 1b criteria, supported by association with genes listed in the OncoKB Cancer Gene list and additional supporting evidence, including cCREs overlapping *RNF43, CDK6, LMO1* and the histone cluster and those with strong contacts to *SOX9* and *KLF3*. Most of the remaining elements (n=90) were assigned to Tier 2, reflecting an absence of an established mechanistic link or direct connection to a recognised cancer gene, rather than a lack of other supporting regulatory evidence. Elements with the lowest evidence scores were assigned to Tier 3 (n=9) and predominantly overlapped uncharacterised loci and non-coding RNAs. Across all tiers, we flagged elements with recurrent mutations in homopolymer runs ≥5bp, repeat regions (n=36) or with predicted disruption to CTCF binding (n=9) to facilitate the cautious interpretation of these candidates.

**Figure 5:**
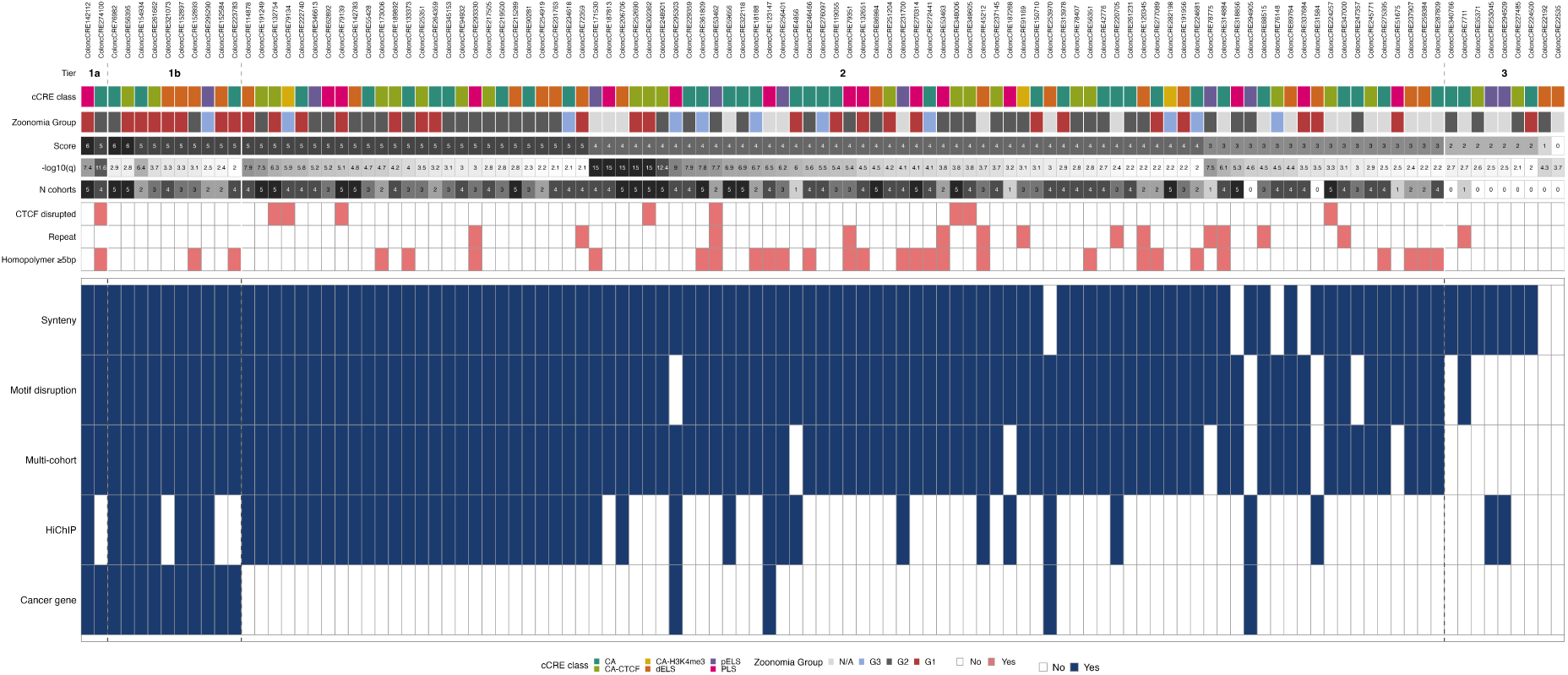
Tiered cCREs and supporting annotations. Summary of evidence for all 111 significant pan-MSS cCREs, ordered by tier and descending evidence score (left to right). **Tier**, tier assignment (see Methods). **cCRE class**, category of cCRE classification (CA, PLS, pELS, dELS, CA-CTCF, CA-H3K4me3). **Zoonomia Group**, category of evolutionary sequence conservation across mammals (G1, G2, G3 or N/A). **Score**, evidence scores (0 –6) shaded from light (low) to dark (high). **-log10(Q)**, DriverPower significance, capped at 15 for visualisation. **N cohorts**, the number of independent cohorts in which recurrent mutations were identified. **CTCF disrupted**, strong predicted disruption of CTCF binding from MotifBreakR. **Repeat**, recurrent mutations identified in regions with dinucleotide or simple tandem repeats. **Homopolymer ≥5bp**, recurrent mutations sit in runs of 5 or more identical bases. **Synteny**, cCRE is found in a region syntenic across species. **Motif disruption**, strong predicted gain or loss of TF binding from MotifBreakR. **Multi-cohort,** recurrent mutations identified in ≥2 independent cohorts. **HiChIP**, chromatin contact between cCRE and gene promoters. **Cancer gene,** cCRE overlaps or has contact with a gene listed in the OncoKB Cancer Gene List.

## Discussion

The identification of non-coding somatic driver mutations in CRC has been limited by challenges including their relative rarity, heterogeneous background mutation rates and a reliance on bulk regulatory annotations that obscure cell-type specific signal. Here, we address these challenges through the construction of a colon epithelial regulatory element map, collation of somatic mutations from 5,224 CRC genomes across five independent cohorts and use of subtype-specific methods to identify recurrently mutated elements above background mutation rate. Our approach enables the recovery of established mutations, discovery of candidate non-coding driver elements and the identification of shared and subtype-specific patterns of regulatory dysregulation. In addition, we provide our annotated colon epithelial regulatory map as a resource for further exploration through the Colon Epithelial Regulatory Atlas (CERA).

*TERT* promoter mutations are the most well characterised non-coding somatic drivers in cancer. In our pan-MSS analysis, a cCRE overlapping the *TERT* promoter was identified among the top significant elements with canonical hotspot mutations in ∼0.7% of tumours, a rate consistent with the reported infrequency of these mutations in CRC compared to other cancer types. Our ability to recover *TERT* promoter mutations, which were not reported in previous large-scale analyses in CRC, likely reflects the greater statistical power afforded by using a larger number of whole genomes, combined with the implementation of a colon-specific background mutation rate approach. Intriguingly, we found enrichment of the *TERT* hotspot mutations in *KRAS* mutant tumours, suggesting a favourable context for *TERT* promoter activation in this subtype. *KRAS* mutations have been shown to increase telomerase activity via MEK/ERK signalling in other cancer types^42^, but this has not been directly demonstrated in CRC and requires further mechanistic investigation.

We also identified a significant cCRE with recurrent mutations spanning a 5bp window at the *TP53* exon 1 splice donor site, showing strong mutual exclusivity with coding *TP53* mutations suggestive of an alternative route to inactivation. Variants at these positions have been documented in ClinVar^43^ as germline pathogenic or likely pathogenic in Li-Fraumeni syndrome but not previously reported as candidate somatic drivers in CRC. However, these results are consistent with reports of somatic *TP53* splice site mutations found between exons 5 to 8 in CRC^44^, which we independently recover in our genome-wide analysis.

Across our analyses, chromatin regulation emerged as a theme associated with candidate non-coding driver elements. Three significant cCREs were found in the 6p22 histone gene cluster including an element upstream of *H3C12*, *H2AC17* and *H2BC17* as well as elements at the linker histones *H1-4* and *H1-5*. Chromatin contact data confirmed interaction with these elements and the promoters of genes in the same locus, including one previously shown to have reduced contact strength and gene expression in CRC compared to normal colon^45^. The alteration of histone genes in cancer has been linked to nucleosome instability, chromatin remodelling and transcriptional dysregulation with a recent pan-cancer study reporting core and linker histone genes among the most frequently mutated^46^. In CRC, the role of histone modifications in tumour development and progression is well established^47^.

Beyond the histone locus, we also identified candidates associated with chromatin modifier genes, which have been previously shown to harbour clonal truncating mutations with positive selection in CRC^48^. These findings suggest that recurrent non-coding mutations may provide an alternative route to epigenetic dysregulation in CRC.

Other significant elements were associated with biological pathways with established roles in CRC including Wnt signalling and actin/ cytoskeleton organisation^49,50^. Aberrant Wnt signalling is a key oncogenic process in CRC, driven by inactivating alterations of *APC* and mutations affecting other Wnt regulators such as *RNF43* and *ZNRF3*. Consistent with these mechanisms, we identified significant elements with recurrent mutations in *APC* splice regions and several Wnt regulator genes (*KREMEN1*, *RNF43*, *AMER2* and *ZNRF3*). Candidate elements associated with actin-cytoskeleton organisation and cell adhesion were also recurrently mutated across MSS CRCs. One such finding was a distal enhancer element located ∼10 kb from *TNS1*, which had strong mutational recurrence and physical contact with the *TNS1* promoter. In CRC, elevated *TNS1* expression promotes proliferation and invasion and is associated with poor overall survival^51^, providing a plausible functional context for this element.

LncRNAs represent an important component of the non-coding genome and their role in cancer biology is becoming increasingly understood. One particularly interesting observation from our study was a significant cCRE overlapping *LINC00511*. In 2024, Genomics England performed non-coding driver analyses in > 2,000 CRC genomes and specifically highlighted a regulatory element at this locus interacting with the *SOX9* promoter in MSS CRCs. We independently identify a significantly mutated annotated colon epithelial cCRE in the same region, confirming physical contact with the promoters of both *LINC00511* and *SOX9*.

While these results indicate biologically plausible candidate non-coding elements in CRC, we acknowledge several limitations that should be considered in their interpretation. First, although our epithelial cCRE map provides improved resolution over bulk annotation, it is derived from normal colon tissue and may not capture regulatory elements specific to tumours. We partially address this through the genome-wide analysis which successfully recovered established coding drivers and identified additional non-coding candidates including *APC* and *TP53* splice sites. Second, not all elements that reached significance in the DriverPower tests necessarily reflect positive selection with some signal likely arising due to unaccounted confounders and passenger mutations. To mitigate this, we used colon tissue features to train background models, excluded low mappability, blacklisted and acrocentric chromosome regions and applied a leave one chromosome arm out cross validation approach with a local adjustment step, producing conservative test statistics. The use of 5 independent cohorts with distinct variant calling pipelines reduces the likelihood that recurrence reflects a cohort-specific technical artefact and we utilise multi-cohort recurrence and other supporting evidence to aid the prioritization of candidates. We highlight caution in the interpretation of candidate elements with recurrent mutations in homopolymer runs and repeats or overlapping CTCF binding sites where elevated mutation rates are known to occur^52^. Finally, we present candidate elements based on convergent evidence but ultimately acknowledge that experimental evidence is required before any candidate can be considered a true driver in CRC.

## Conclusions

In this study, we address challenges in the prioritization of non-coding somatic variants by integrating mutations from >5,000 colorectal cancer genomes with a colon epithelial *cis*-regulatory element map and fitting cancer- and subtype-specific background mutation rate models. We identify significant regulatory elements overlapping established non-coding driver regions and candidate elements associated with Wnt signalling and chromatin regulation, in addition to subtype-specific enrichment of *TERT* promoter mutations in *KRAS*-mutant tumours. Together, these results provide an annotated regulatory element map in colon epithelial cells and a framework for the prioritization of non-coding variants, expanding the set of candidate non-coding drivers in CRC.

## Methods

### Collation of somatic mutations and pre-processing

Collation of CRC WGS-derived short somatic mutations and associated metadata from Genomics England, Hartwig Medical Foundation (HMF), ICGC DACO, Nunes., et al and Diaz-Gay., et al was conducted in line with the relevant data access procedures for each cohort. Access to the Genomics England short somatic mutation VCF files and associated metadata was obtained through the research environment under the project ID RR902^53^. HMF data was obtained through the Google Cloud Project under data access request submission DR-409. (https://www.hartwigmedicalfoundation.nl/en/data/data-access-request/). ICGC DACO data was obtained through the approved access request DACO-3373 (https://daco.icgc-argo.org/). Diaz-Gay et al., data was accessed in the European Genome-phenome Archive (EGA) by submission of a data access request to the Wellcome Trust Sanger Institute Cancer Genome Group for EGAS00001003774. Data from Nunes et al., (https://www.nature.com/articles/s41586-024-07769-3) is publicly available through the European Nucleotide Archive (ENA) under accession number PRJEB61514.

For each cohort, Variant Call Format (VCF) files containing short somatic mutations were downloaded and filtered to include PASS only variants and remove those with population frequency > 1% in the gnomAD database (v4.1.1).

### Mutational signatures

For HMF and ICGC cohorts (*n = 1,232*), microsatellite instability (MSI) status was inferred using mutational signature analysis. SigProfilerAssignment^54^ (v1.2.6) was used to analyse somatic variants with the *cosmic_fit* function with: input_type = “vcf”, context_type = “96” genome_build = “GRCh38”, cosmic_version = 3.5. Established mismatch repair deficiency (MMRd) signatures SBS6, SBS14, SBS15, SBS20, SBS21, SBS26 and SBS44 were used to classify MSI status. POL-mutant tumours were identified using SBS10a/b and remaining samples that lacked enrichment of MSI and POL signatures were classified as MSS. The method was subsequently applied to cohorts with previously annotated MSI status to assess concordance. In tumours with unusually elevated mutation burden, not explained by MSI or POL, signatures associated with potential sequencing artefacts (SBS46, SBS54, SBS37 and SBS87) were assessed.

### Annotation of KRAS, BRAF and POL mutations

Somatic mutation files were filtered to include only *BRAF*, *KRAS*, *POLE* and *POLD1* genomic coordinates and annotated using the OncoKB^55^ API (v.4.1). First, all VCF files were converted to MAF format using vcf2maf with the –custom-enst option. The MafAnnotator.py script was then used to annotate variants in canonical transcripts with HGVSp_Short. Samples with mutations classified as either “Oncogenic” or “Likely Oncogenic” by OncoKB were considered mutant.

### Hypermutation status

Hypermutated (HM) samples were identified using total short somatic mutation counts with thresholds defined separately in each cohort using the upper quartile + (1.5 × interquartile range). HM tumours with significant proportions of counts associated with sequencing artefact signatures were removed.

### Single cell ATAC-seq data processing

Fragment files corresponding to colon tissue from HuBMAP (*n = 36*) and ENCODE (*n = 10*) scATAC-seq experiments were downloaded and used to create Arrow files in ArchR^56^ (v1.0.3) with the createArrowFiles function. Cells with TSS enrichment scores < 5 were removed and dataset-specific cutoffs for the minimum number of mapped fragments were determined, ranging from 1,000 to 6,000 fragments per cell. The addDoubletScores function in ArchR was used with default parameters to assign inferred doublet information to each sample and doublets were removed using filterDoublets with the filterRatio parameter set to 1.2. Dimensionality reduction was performed on filtered ENCODE samples using AddIterativeLSI with iterations = 2, resolution = 0.2, sampleCells = 10000, varFeatures = 15000, dimsToUse = 1:15. Clusters were determined using addClusters with the LSI reduced dims and resolution = 0.4. Gene activity scores of known marker genes were used to identify epithelial and non-epithelial cell clusters and a combined ENCODE epithelial cell project was created. HuBMAP samples were subset to include only cells in the previously published epithelial cell barcodes^57^ and then combined with ENCODE epithelial cells into a single ArchR project. Dimensionality reduction was performed on the combined epithelial project using AddIterativeLSI with iterations = 3, resolution = c(0.1, 0.2), sampleCells = 20000, varFeatures = 15000, dimsToUse = 1:25. Harmony^58^ was run on the LSI reduced dimensions using the AddHarmony function to mitigate batch effects, grouping by donor. Specific epithelial cell types for ENCODE cells were determined by KNN-based label transfer (k = 25), with ENCODE cells assigned to the majority annotation of their 25 nearest HuBMAP neighbours in the harmony embedding space. Gene activities of marker genes for stem, transit-amplifying, enterocytes, goblet and enteroendocrine cells were assessed and visualised on UMAP.

### Peak calling

ArchR implements an iterative peak calling strategy, which enabled the generation of a consensus peak set across colon epithelial cells. The AddGroupCoverages function was used with group = “EpiCellTypes” to merge cells into groups by cell type for pseudobulk peak calling. Peaks were called using MACS2 on the pseudobulked cells with addReproduciblePeakSet and added to the ArchR project with addPeakMatrix. Consensus peaks were exported in BED format using the R package rtracklayer (v1.70.1). Due to the small number identified, cells labelled as Tuft were omitted from peak calling and not included in the final consensus peak set.

### Generation of bigWig files

The getGroupBW function was used with groupBy = “Sample”, normMethod = “ReadsinTSS”, tileSize = 100 to generate sample-level bigWig signal files.

### Candidate *cis*-regulatory elements pipeline

Candidate *cis*-regulatory regions (cCREs) were created using the ENCODE cCRE generation pipeline, adapted to utilize consensus epithelial scATAC peaks from ArchR as anchors. Average signal in the colon epithelial peaks was computed across all scATAC samples using bigWigAverageOverbed^59^ and peaks with signal below the 10^th^ percentile cutoff were removed. Colon H3K4me3 (×9), H3K27ac (×9) and CTCF (×12) ChIP-seq was obtained from ENCODE and integrated with chromatin accessibility using bigWigAverageOverbed. Resulting signals were z-score normalised and used to determine maximum z-scores in each peak from all assays. The final list of colon epithelial cCREs was annotated by identifying highly accessible peaks, their distance from gene transcription start sites and overlapping ChIP-seq signal. Promoter-like signatures (PLS) were defined as peaks within 200bp of a gene TSS with H3K4me3 signal z-score > 1.28. Proximal and distal enhancer-like signatures (pELS and dELS) were defined as peaks with H3K27ac signal > 1.28 (pELS > 200bp and < 2,000bp; dELS > 2,000bp). Peaks without high H3K4me3 or H3K27ac signal but with high CTCF signal were defined as chromatin-accessible CTCF (CA-CTCF). Those with high H3K4me3 signal but located further than 200bp from a gene TSS were defined as chromatin-accessible H3K4me3 (CA-H3K4me3). Remaining peaks with accessibility z-score > 1.28 but no supporting histone or CTCF ChIP-seq signal were labelled chromatin-accessible only (CA-only). A version of the cCRE pipeline was also run using bulk colon chromatin accessibility datasets from ENCODE (DNase ×6, ATAC ×9). Bedtools^60^ intersect (v2.31.1) was used to identify overlap between colon epithelial cCREs, ENCODE v4 cCREs and bulk-derived colon cCREs.

### Evolutionary conservation in cCREs with UCSC liftOver

To identify single cell epithelial cCREs with evolutionary sequence conservation, a cross-species analysis was performed against the mouse (mm39) and dog (canFam6) reference genomes using UCSC LiftOver^61^ (v482). Reciprocal best chain files (hg38.mm39.rbest.chain.gz and hg38.canFam6.rbest.chain.gz) were obtained from the UCSC server and used to lift cCREs from hg38 to mm39 and CanFam6. Two minimum sequence identity thresholds (minMatch = 0.5 and minMatch = 0.9) were used to classify cCREs based on their level of conservation.

### Integration of Zoonomia mammalian sequence conservation data

The Zoonomia 241-way phyloP bigWig file was retrieved from the UCSC Cactus genomic alignments repository (https://cglgenomics.ucsc.edu/data/cactus/) and used with bigWigAverageOverbed to compute average phyloP scores in colon epithelial cCREs. The Cactus genome alignment file (HAL format) for 240 species was also downloaded and processed using halLiftover (v2.2) with the –noDupes flag. For each cCRE, the fraction of lifted bases to each of the other mammalian genomes was determined and used to group cCREs following the approach of Zoonomia. The number of mammals that aligned ≥90% (N_1_) and ≤10% (N_2_) of each cCRE was computed and used to define three distinct evolutionary groups:

- Group 1 (G1; Highly-conserved): N_1_ ≥ 120 and N_2_ ≤ 25
- Group 2 (G2; Actively-evolving): 20 ≤ N_1_ ≤ 50 and N_2_ ≤ 120
- Group 3 (G3; Primate-specific): N_1_ ≤ 50 and N_2_ ≥ 180

### Synteny analysis

Syntenic regions between the human (hg38), mouse (mm39) and dog (canFam6) genomes were determined using the GENESPACE R package^62^ (v1.3.1) with default parameters. Syntenic block coordinates were extracted from the GENESPACE output. Regions conserved between the human-mouse and human-dog comparisons were identified using the subsetByOverlaps function from GenomicRanges. Colon epithelial cCREs were then classified as syntenic or non-syntenic based on overlap with the syntenic blocks.

### GO enrichment analysis

The rGREAT package^63^ (v2.14.0) was used to perform GO enrichment analysis on cCREs split by evolutionary conservation group (G1, G2 and G3) independently and for all significant cCREs and genome-wide bins using all cCREs as the background. Biological processes with BH-adjusted p-values < 0.05 were considered statistically significant.

### Data preparation for DriverPower analysis

We adapted DriverPower^64^ (v1.0.1) to facilitate the analysis of colon epithelial cCREs and genome-wide bins using the GRCh38 reference. 1kb bins were generated across the genome with bedtools makewindows and masking was applied to remove low-quality and coding regions. Genome mappability was obtained from the Hoffman lab^65^ (https://bismap.hoffmanlab.org/raw/hg38/k100.umap.bedgraph.gz), filtered to retain only regions with a mappability score = 1 and converted to BED format. Regions were then sorted and merged to produce a contiguous uniquely mappable genome. The final callable bed was generated from the highly mappable genome by excluding genomic loci in the ENCODE blacklist (https://www.encodeproject.org/annotations/ENCSR636HFF/) and annotated CDS from the GRCh38 reference genome (GENCODE release v47).

Following the DriverPower workflow, response tables were prepared using the prepare.py script (updated with GRCh38 chromosome sizes) using mutation counts in 1kb bins and cCREs for each CRC subtype (1. MSS nHM, 2. MSS nHM *BRAF* w/t *KRAS* w/t, 3. MSS nHM *KRAS* mt, 4. MSS nHM *BRAF* mt, 5. MSI). Resulting whitelisted elements were removed if their callable length was <10% of the original length. Elements on short arms from acrocentric chromosomes (chr13p, chr14p, chr15p, chr21p and chr22p) were also removed prior to BMR model construction and inference.

### Construction of background mutation rate models

Construction of a DriverPower background mutation rate (BMR) model requires training elements (1kb bins / cCREs) and features. To build feature tables, we collated a total of 174 colon tissue/ HCT116 features including nucleotide context, epigenomic signals, replication timing and evolutionary sequence conservation (Table S5). Fractions of 2-mers and 3-mers in each genomic bin were determined using the GRCh38 reference genome. HCT116 early and late fraction replication timing data was acquired from the 4DN data portal under the accession 4DNESXPNEE4Q^66^ and converted to bigWig format using bedGraphToBigWig. Average signal from all bigWig files was calculated across cCREs and 1kb genomic bins using bigWigAverageOverBed. Colon features and response tables were used to train a gradient boosting machine model with the DriverPower model function. A leave one chromosome arm out cross-validation approach was utilised with one arm held for testing each time while the remaining arms were used to train the BMR model until the entire genome was analysed (minus acrocentric arms).

### DriverPower inference

Each chromosome arm was tested using the DriverPower infer.py script with the relevant BMR model (trained on all arms minus the arm used for testing). The standard DriverPower inference uses a single genome-wide background mutation rate prediction (nPred) for each element. To account for residual confounders not captured by the BMR model (e.g., copy-number variation), we implemented a local background scaling step. For each test element, a local scaling factor was calculated from the observed to nPred mutation counts, summed across non-overlapping 1kb flanking bins within ±0.5Mb of the element (truncated at chromosome ends):

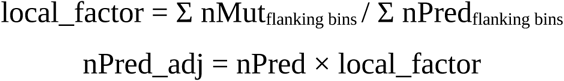

Final model predictions (nPred_adj) represent the BMR prediction rescaled by the local mutation rate (Supplementary Result 2). 1kb non-coding bins / cCREs with *q* < 0.01 were considered significant and more frequently mutated than expected under the BMR model and relative to the local mutation rate.

### Statistical tests and mutual exclusivity

Mutual exclusivity between coding and non-coding mutations and enrichment of *TERT* promoter mutations between *KRAS/BRAF* wild-type and *KRAS*-mutant tumours were assessed using two-sided Fisher’s Exact tests with the fisher.test() function in R.

### TP53 expression and copy number analysis

Matched RNA-seq data from a subset of patients in the Nunes et al., cohort (ArrayExpress:E-MTAB-12862) was used to compare *TP53* expression (transcripts per million, TPM) between splice-site mutation carriers and wild-type tumours with a two-sided Wilcoxon rank-sum test (wilcox.test() in R). Tumours with coding *TP53* mutations were excluded from the wild-type group. Copy number was extracted from VCF files available in the same patients (ENA:PRJEB61514).

### MotifBreakR analysis

The R package MotifBreakR^67^ (v2.24.0) was used to predict the impact of recurrent candidate driver mutations within significant cCREs and 1kb bins on transcription factor binding with position weight matrices from the JASPAR^68^ and HOCOMOCO^69^ motif databases. Mutations with effect = “strong” were considered for downstream interpretation.

### Integration of HiChIP data

Chromatin loop contacts (BEDPE) from HiChIP data in colorectal tissue (n=7) and matched normal colon (n=2) were obtained from Johnstone et al^45^ (GEO:GSE133928) and coordinates lifted to hg38 with UCSC LiftOver. Loops with ≥2 contacts in ≥2 independent samples and total counts ≥10 were retained for further analysis. Candidate elements were intersected with both anchors in each loop using bedtools and linked to genes where the element overlapped one anchor and its paired anchor overlapped a gene promoter (TSS ±2 kb, GENCODE v47).

### Tier assignment of candidate cCREs

Significant cCREs were prioritised by assigning scores based on integrated evidence criteria: synteny, cross-species conservation, recurrence in multiple cohorts, predicted transcription factor motif disruption, chromatin loop contacts and association with genes listed in the OncoKB Cancer Gene List. Elements were assigned to Tier 1a if supported by additional experimental or expression-based evidence. Remaining elements were assigned to Tier 1b if they were supported by at least 5 types of evidence in addition to either overlapping or having contact with a gene listed in the OncoKB list. Elements with a score ≥5 alone were classified as Tier 2 and all other elements as Tier 3. Sequence context around recurrent mutations was derived from the hg38 reference genome and elements with homopolymers (≥5) and repeats were flagged, in addition to those predicted to disrupt CTCF motifs.

## Declarations

### Ethics approval and consent to participate

Not applicable

### Consent for publication

Not applicable

## Data Availability

Data from the National Genomic Research Library (NGRL) used in this research are available within the secure Genomics England Research Environment. Access to NGRL data is restricted to adhere to consent requirements and protect participant privacy. Data used in this research include: short somatic VCF files for patients with active consent in the colorectal cancer cohort and associated clinical metadata. File paths and data used in the study for actively consenting participants can be found in: /regecip/cancer_colorectal/rhagan/gel_crc_metadata_final.tsv

Access to NGRL data is provided to approved researchers who are members of the Genomics England Research Network, subject to institutional access agreements and research project approval under participant-led governance. For more information on data access, visit: https://www.genomicsengland.co.uk/research

Data from the Hartwig Medical Foundation cohort is available through a formal data access request (https://www.hartwigmedicalfoundation.nl/en/data/data-access-request/). Information about the types of files available can be found here: https://hartwigmedical.github.io/documentation/data-access-request-guide.html

Data from the International Cancer Genome Consortium (ICGC) is available through the ICGC Data Access Compliance Office (https://daco.icgc-argo.org/)

VCF files (EGAD00001015486) and metadata (EGAD00001015437) from the Mutographs project are available through the European Genome-phenome Archive (EGA) under the accession EGAS00001003774. Access is subject to approval from the Wellcome Trust Sanger Institute Cancer Genome Group (https://www.sanger.ac.uk/about/research-policies/open-access-science/)

Data from Nunes et al is publicly available through the European Nucleotide Archive under PRJEB61514 (https://www.ebi.ac.uk/ena/browser/view/PRJEB61514)

## Code availability

Code used in this study is available at https://github.com/ryan-hagan/NoCoSMiCC

## Acknowledgements

We gratefully acknowledge the participants of the National Genomic Research Library (NGRL), whose contributions made this research possible. Secure access to the NGRL under project ID RR902 was provided by Genomics England, which delivers the NGRL in partnership with NHS England, and is wholly owned by the UK Department of Health and Social Care. The NGRL contains participants’ health data collected by the NHS as part of their care, along with samples and data from their participation in research, for which fully informed consent has been obtained. This includes genomic and clinical data provided through the NHS Genomic Medicine Service, as well as data obtained through research studies, including the 100,000 Genomes Project and the Generation Study, both of which are delivered in partnership with the NHS, and from other research cohorts involving external collaborators.

This publication and the underlying study have been made possible partly based on data that Hartwig Medical Foundation and the Center of Personalised Cancer Treatment (CPCT) have made available to the study through the Hartwig Medical Database. We acknowledge the data producers and clinical contributors of the International Cancer Genome Consortium (ICGC) for providing access to controlled data through the Data Access Compliance Office (DACO) under DACO-3373. We also thank the authors of the Mutographs and Nunes et al. studies for generating and providing data used in this research.

Computational resources and support were provided by the Irish Centre for High-End Computing (ICHEC).

## Author contributions

S.J.F. conceived the initial study. S.J.F. and R.H. designed the analytical approach. RH. performed data collation, integration, processing and analysis, generated figures, developed CERA and drafted the manuscript. S.J.F. acquired funding and provided study supervision.

