## Supplementary information for "A colon epithelial regulatory atlas reveals candidate non-coding somatic drivers across 5224 colorectal cancer genomes"

This document outlines the supplementary material for:

**Supplementary tables:**

**Table S1:** Consensus colon epithelial scATAC-seq peaks by cell type

**Table S2:** Annotated colon epithelial cCREs with synteny and Zoonomia evolutionary conservation group

**Table S3:** Bulk-derived colon cCREs, annotated by chromatin state category

**Table S4a:** Top 20 GREAT Biological Process terms for Group 1 (highly conserved) cCREs, ranked by BH-adjusted p-value

**Table S4b:** Top 20 GREAT Biological Process terms for Group 2 (actively evolving) cCREs, ranked by BH-adjusted p-value

**Table S4c:** Top 20 GREAT Biological Process terms for Group 3 (primate-specific) cCREs, ranked by BH-adjusted p-value

**Table S5:** Features used in background mutation rate (BMR) model training (n = 174), classified by category and source

**Table S6:** Background mutation rate (BMR) model training performance by subtype, summarised across leave-one-chromosome-arm-out training folds (mean +/- SD)

**Table S7:** Significantly mutated cCREs in pan-MSS non-hypermutated CRC (Q < 0.01), with evolutionary conservation group and synteny status.

**Table S8:** Predicted disruption to ETS-family TFs in MotifBreakR results for *TERT* promoter hotspots within ColoncCRE274100

**Table S9:** TP53 expression and copy number status in patients with *TP53* exon 1 splice-site mutations (Nunes cohort)

**Table S10:** Significant cCREs specific to *KRAS/BRAF* wild-type tumours

**Table S11:** Significant cCREs specific to *KRAS* mutant tumours

**Table S12:** Significantly mutated cCREs in MSI tumours (Q < 0.01), with evolutionary conservation group and synteny status

**Table S13:** Significantly mutated 1kb bins in pan-MSS tumours (Q < 0.01), with coding sequence included

**Table S14:** Significantly mutated 1kb bins in pan-MSS tumours (Q < 0.01), non-coding only

**Table S15:** Significantly mutated colon epithelial cCREs (Q < 0.01) independently recovered in a genome-wide 1kb non-coding bin analysis in pan-MSS tumours

**Table S16:** Mutual exclusivity between recurrent noncoding *TP53* splice-site mutations and coding TP53 mutations

**Table S17:** Subtype-specific 1kb bins in *KRAS/BRAF* wild-type tumours

**Table S18:** Subtype-specific 1kb bins in *KRAS* mutant tumours

**Table S19:** Predicted transcription factor binding disruption from MotifBreakR at recurrently mutated cCREs in pan-MSS tumours

**Table S20:** Predicted transcription factor binding disruption from MotifBreakR at recurrently mutated cCREs in KRAS/BRAF wild-type tumours

**Table S21:** Predicted transcription factor binding disruption from MotifBreakR at recurrently mutated cCREs in KRAS mutant tumours

**Table S22:** Tier assignment and supporting evidence for all 111 pan-MSS cCREs

**Supplementary figures:**

**Fig. S1**: ArchR processing and identification of epithelial cells for consensus peak calling

**Fig. S2**: UMAP projections showing gene scores for *RAB6B* and *LGR5* in the combined ENCODE and HuBMAP datasets.

**Fig. S3**: Consensus epithelial peaks across the colon epithelial differentiation hierarchy

**Fig. S4**: Distribution of signal z-scores for H3K4me3, H3K27ac, CTCF and chromatin accessibility (scATAC) across cCRE categories and regions that didn’t meet thresholds for cCRE classification.

**Fig. S5**: Evolutionary sequence conservation of colon epithelial cCREs by Zoonomia conservation group.

**Fig. S6**: GO enrichment analysis of colon epithelial cCREs, stratified by evolutionary sequence conservation group

**Fig. S7**: Recurrent mutations and sequence context in the top significantly mutated cCREs in pan-MSS tumours

**Fig. S8**: Functional characterisation of splice site mutations in ColoncCRE142112

**Fig. S9**: Q-Q plots and observed versus expected mutations per chromosome arm for MSS KRAS/BRAF wild-type and *KRAS*-mutant tumours

**Fig. S10**: Copy number and local adjustment analysis

**Fig. S11**: Q-Q plots before and after local adjustment per chromosome arm

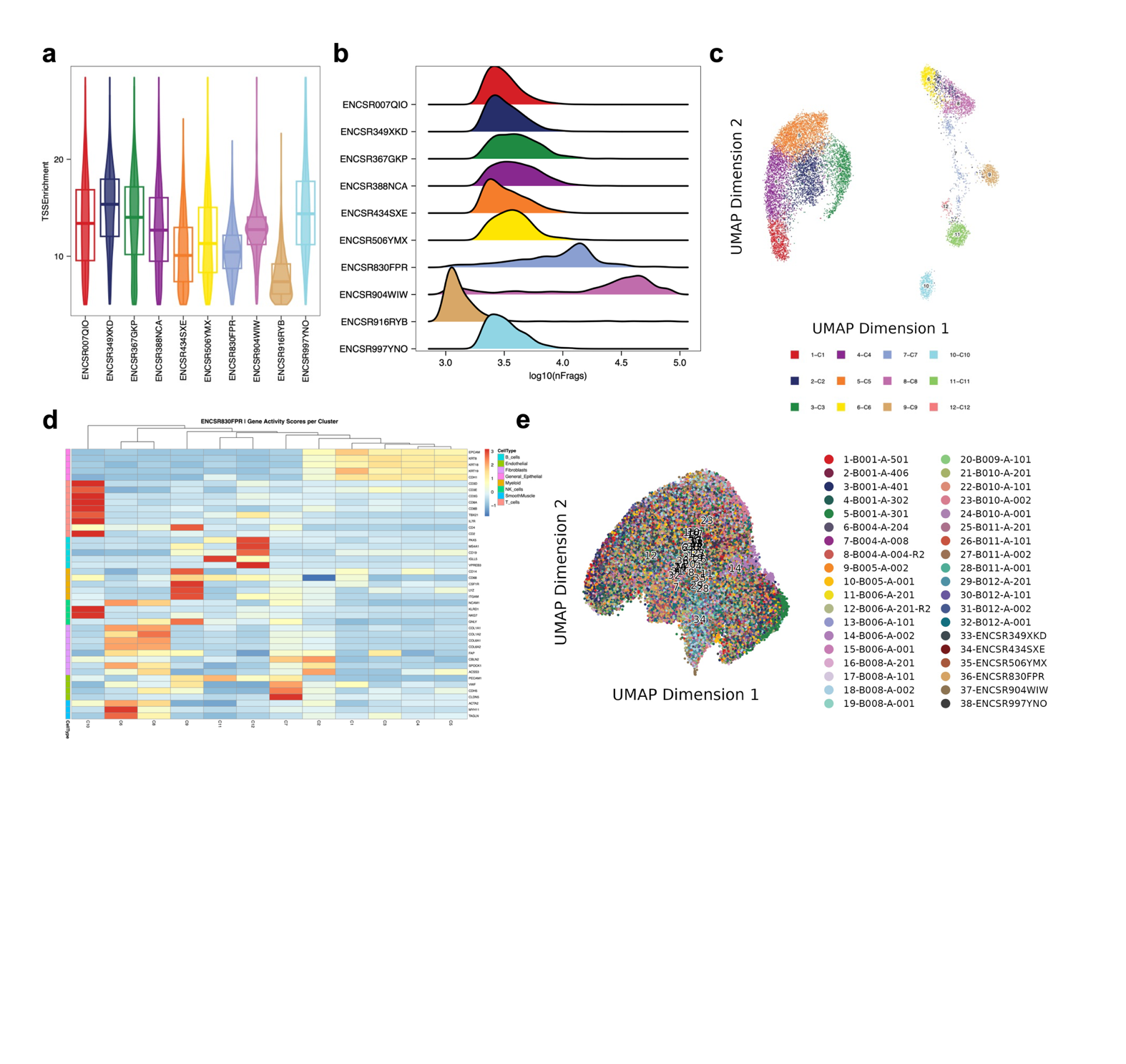

**Figure S1: ArchR processing and identification of epithelial cells for consensus peak calling. (a)** Transcription start site (TSS) enrichment scores across 10 ENCODE scATAC-seq datasets. **(b)** Ridge plots showing the distribution of log10(number of fragments) per cell for each of the ENCODE datasets. **(c)** UMAP of a representative sample (ENCSR830FPR) following quality filtering and clustering, coloured by cluster assignment (C1-C12). **(d)** Heatmap of gene activity scores for marker genes across clusters in ENCSR830FPR, including markers enabling the identification of epithelial cells (e.g., *EPCAM*, *KRT8*, *CDH1*). **(e)** Integrated UMAP of epithelial cells from all ENCODE and HuBMAP scATAC-seq datasets, coloured by sample.

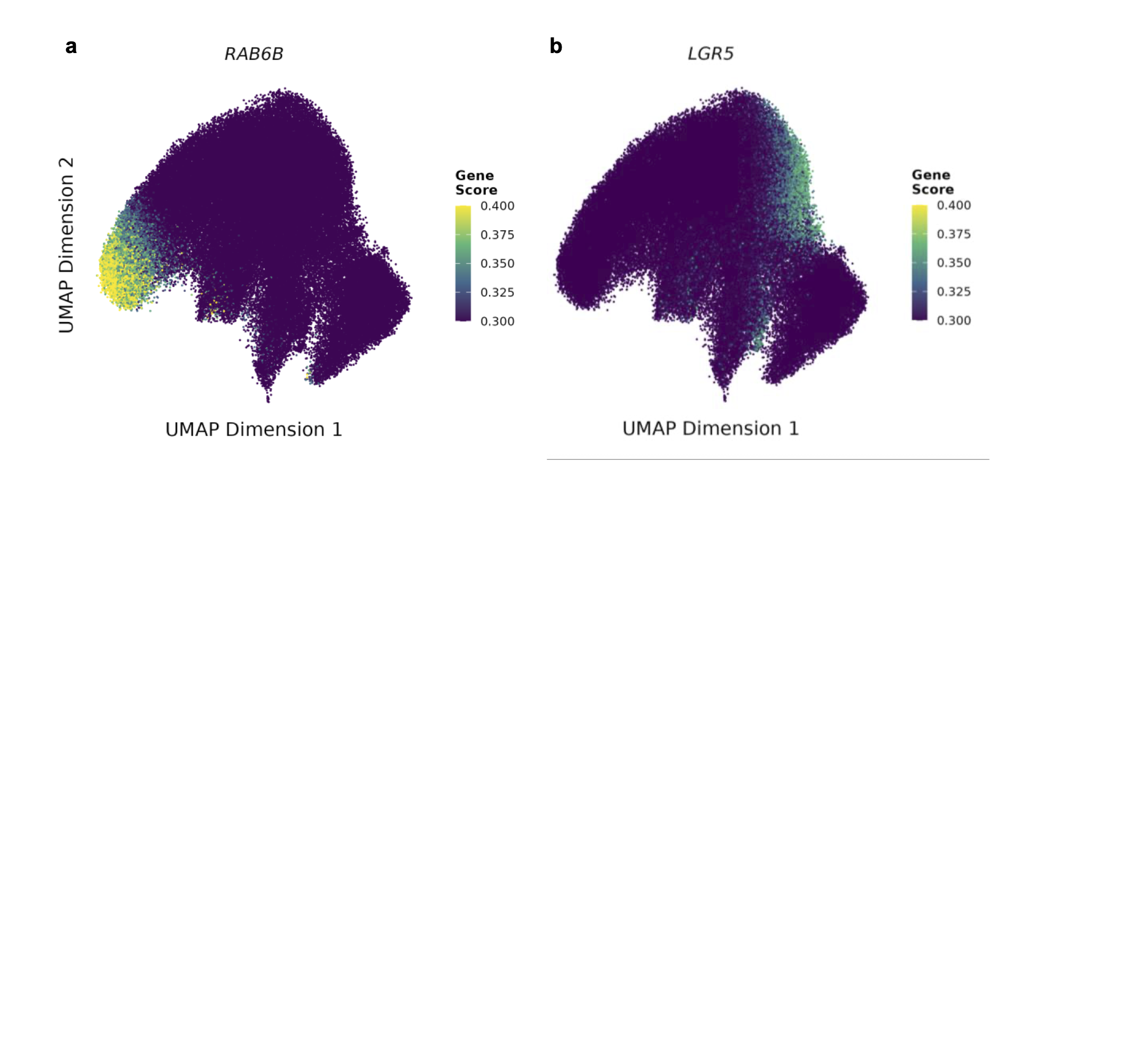

**Figure S2:** UMAP projections showing gene scores for *RAB6B* and *LGR5* in the combined ENCODE and HuBMAP datasets.

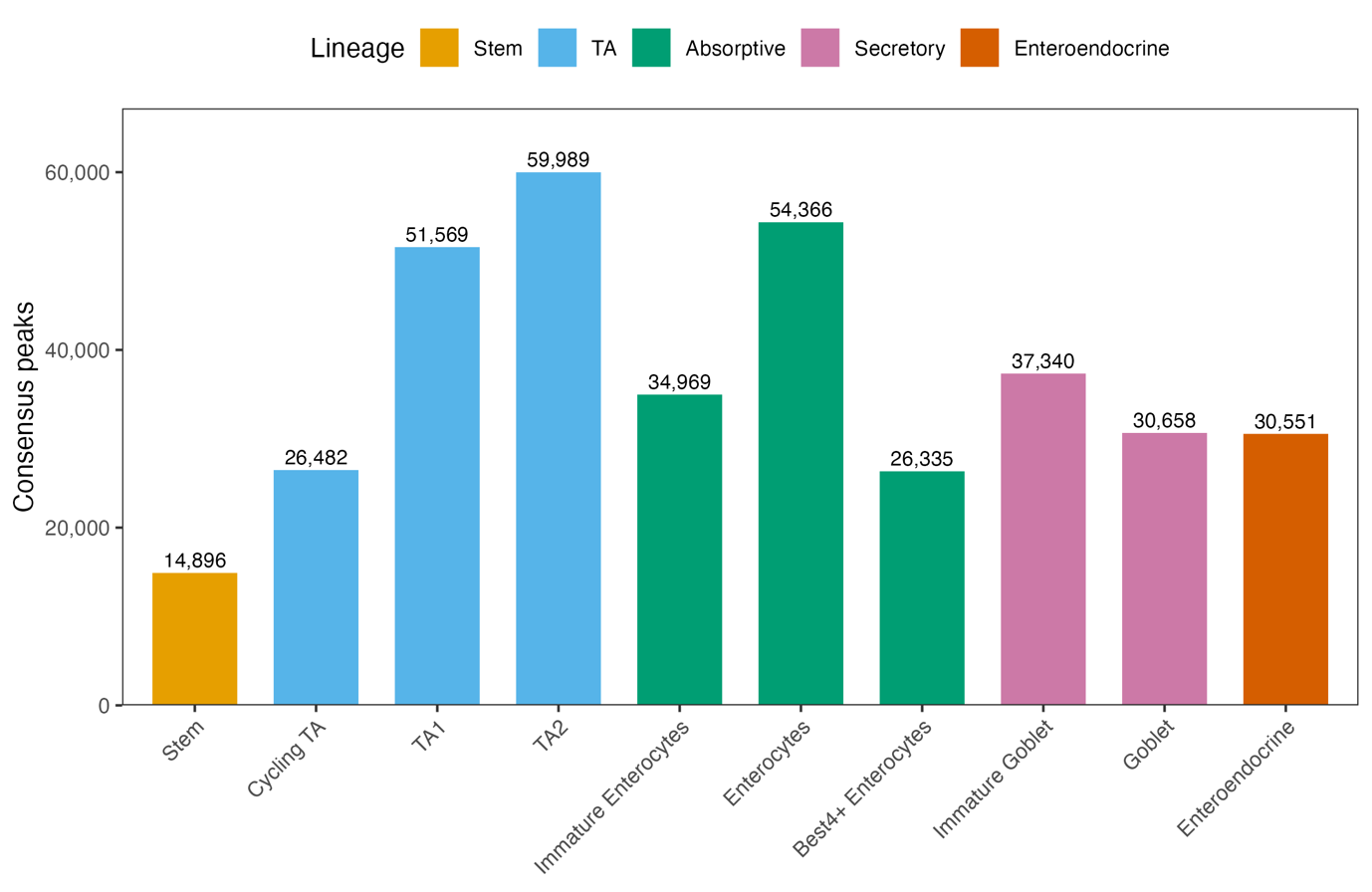
**Figure S3: Consensus epithelial peaks across the colon epithelial differentiation hierarchy.** The number of pseudo-bulk peaks for each epithelial cell type, ordered from stem cells through transit-amplifying (TA) cells to differentiated absorptive and secretory lineages**.**

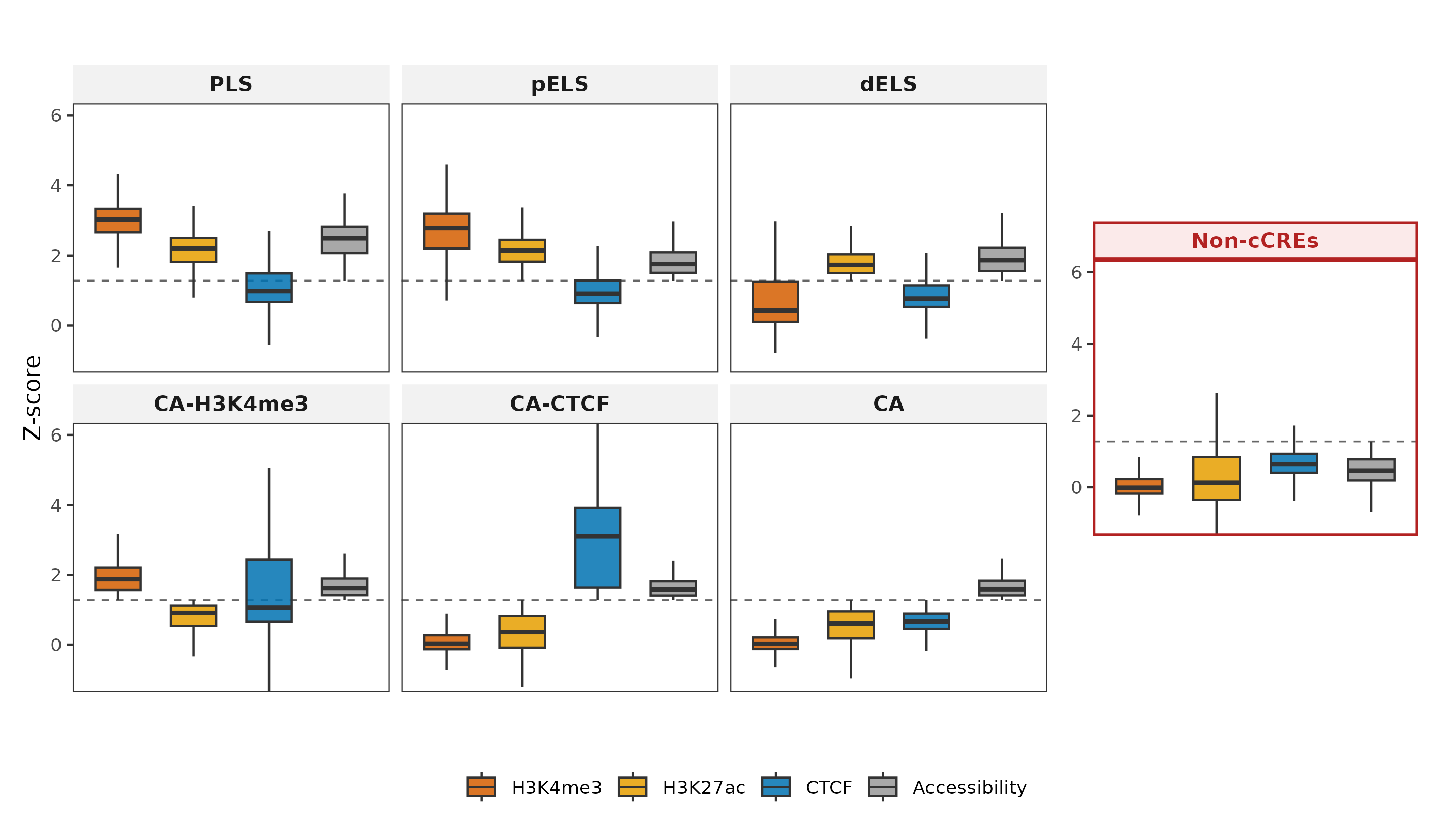
**Figure S4:** Distribution of signal z-scores for H3K4me3, H3K27ac, CTCF and chromatin accessibility (scATAC) across cCRE categories and regions that didn’t meet thresholds for cCRE classification.

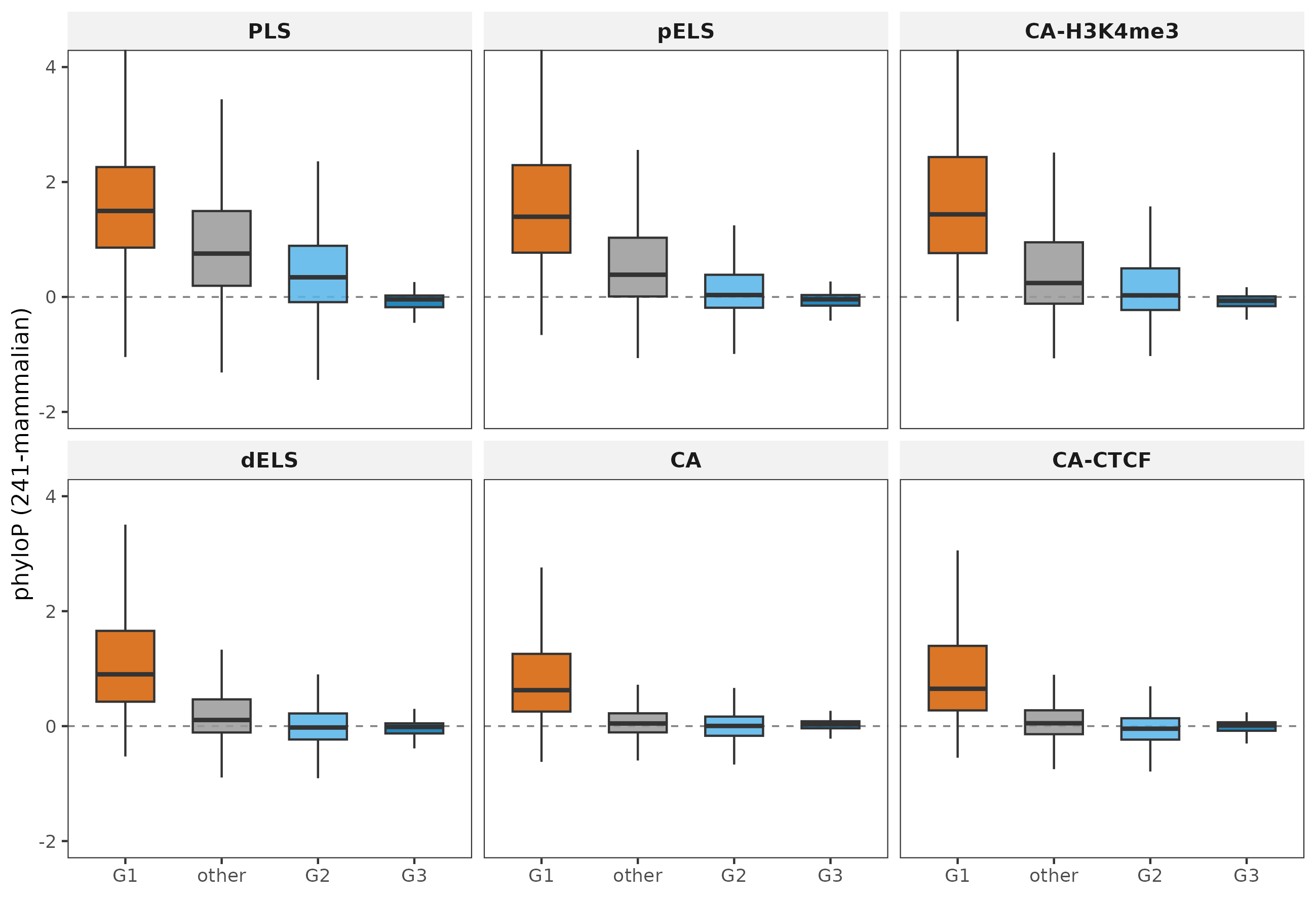
**Figure S5:** Evolutionary sequence conservation of colon epithelial cCREs by Zoonomia conservation group.

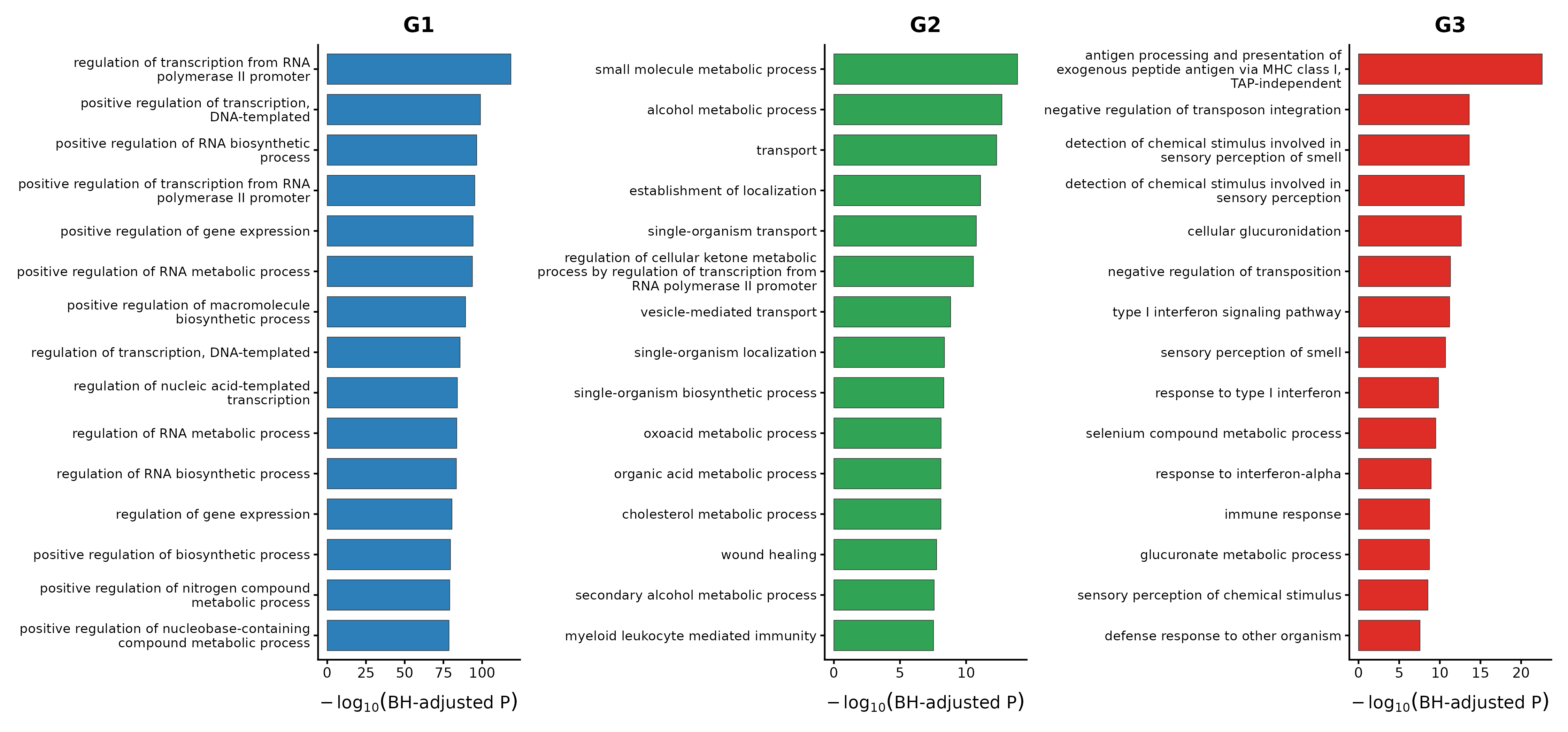
**Figure S6:** GO enrichment analysis of colon epithelial cCREs, stratified by evolutionary sequence conservation group (G1, highly conserved; G2, actively evolving and G3, primate-specific).

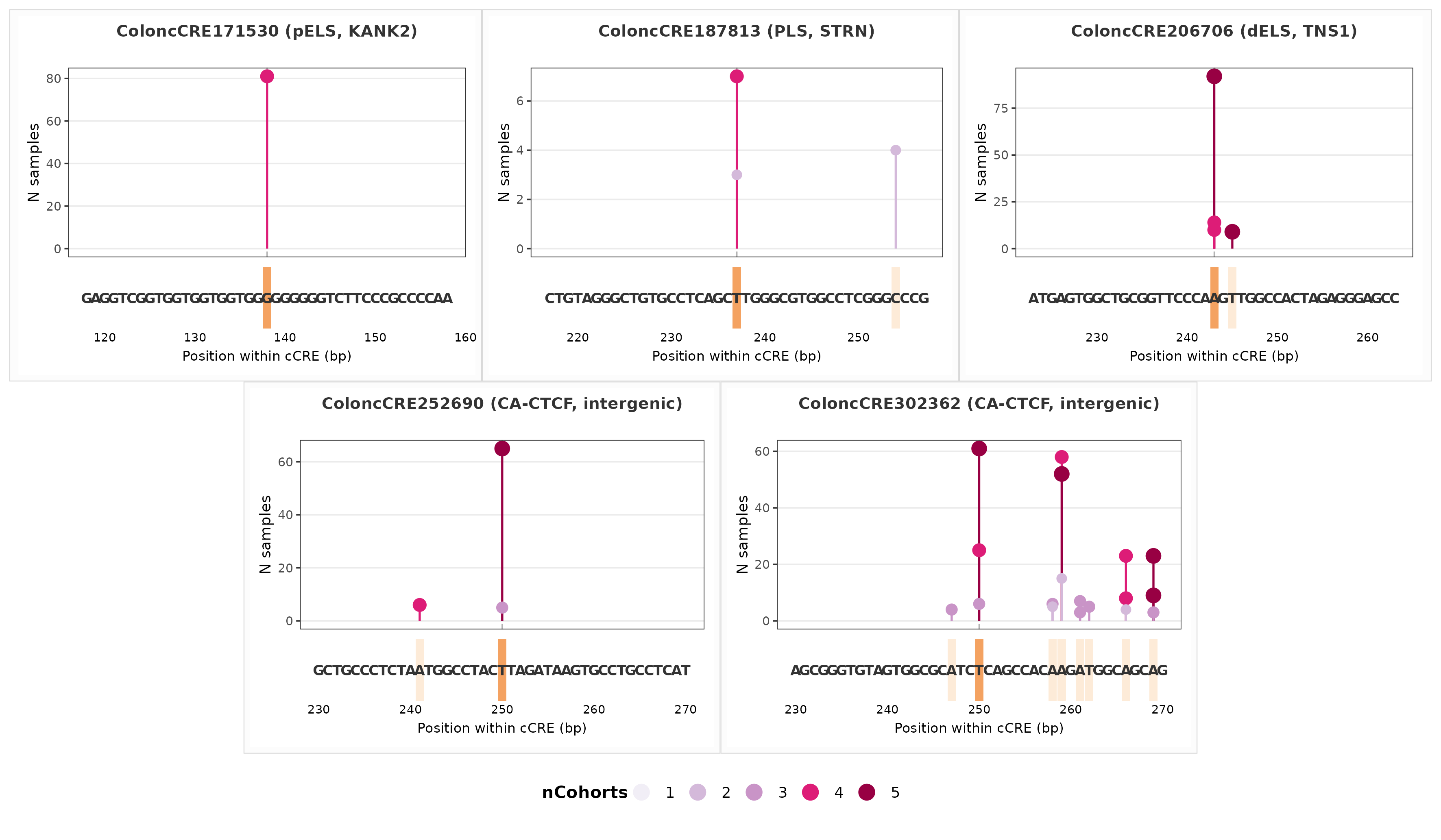
**Figure S7: Recurrent mutations and sequence context in the top significantly mutated cCREs in pan-MSS tumours.** Mutations within ±20bp of dominant positions in each of the five top significant cCREs, coloured by the number of cohorts. Dominant positions are highlighted in dark orange with other recurrent mutations in light orange.

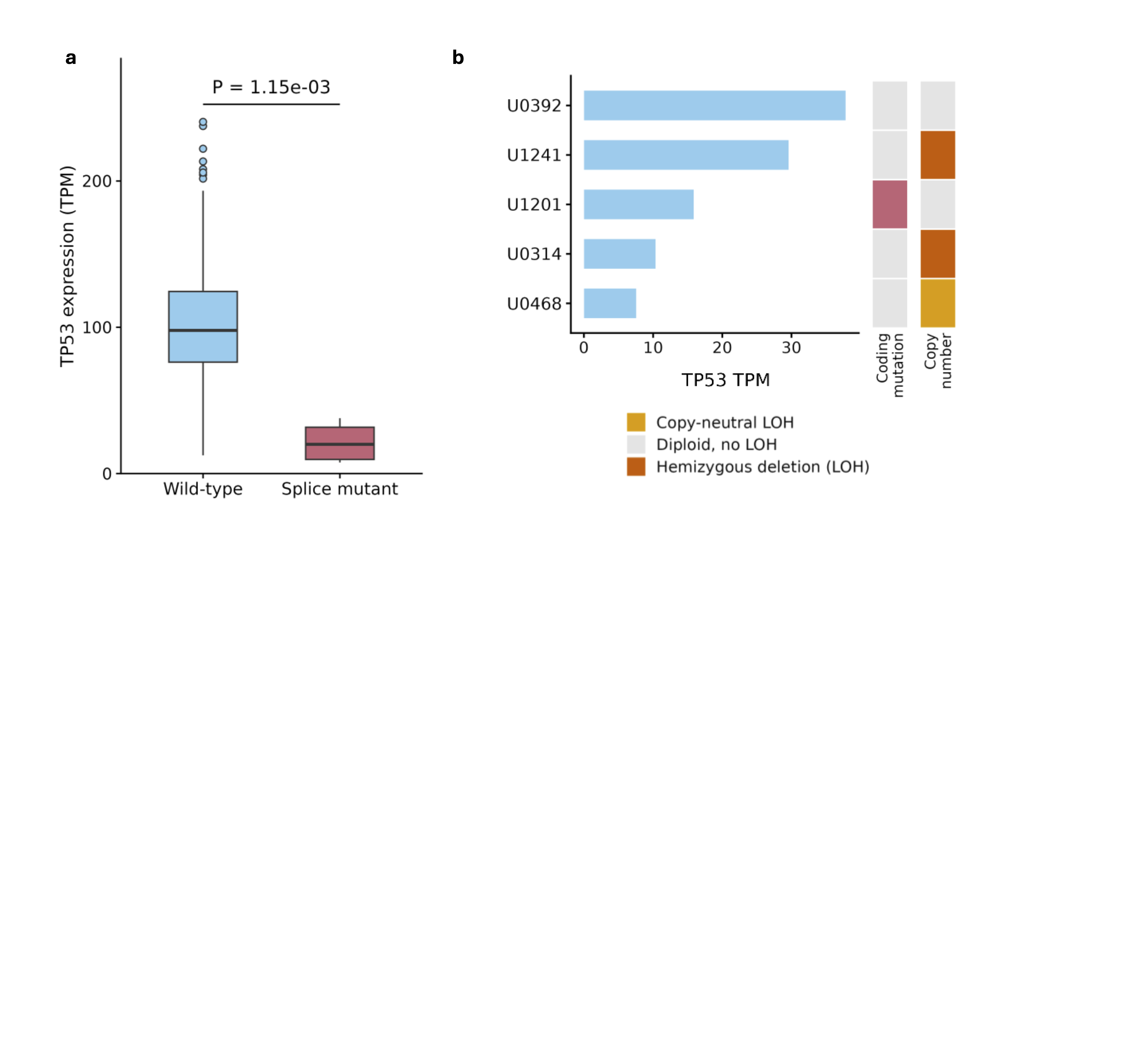
**Figure S8: Functional characterisation of splice site mutations in ColoncCRE142112. (a)** TP53 expression (Transcripts per million, TPM) in carriers of recurrent splice site mutations (chr17:7687372-7687376) in the Nunes cohort (n=4) compared with TP53 wild-type tumours (n=279). Comparison excluded 1 patient with coding TP53 and splice site mutations. (b) Expression and copy number status at the TP53 locus in the five carriers.

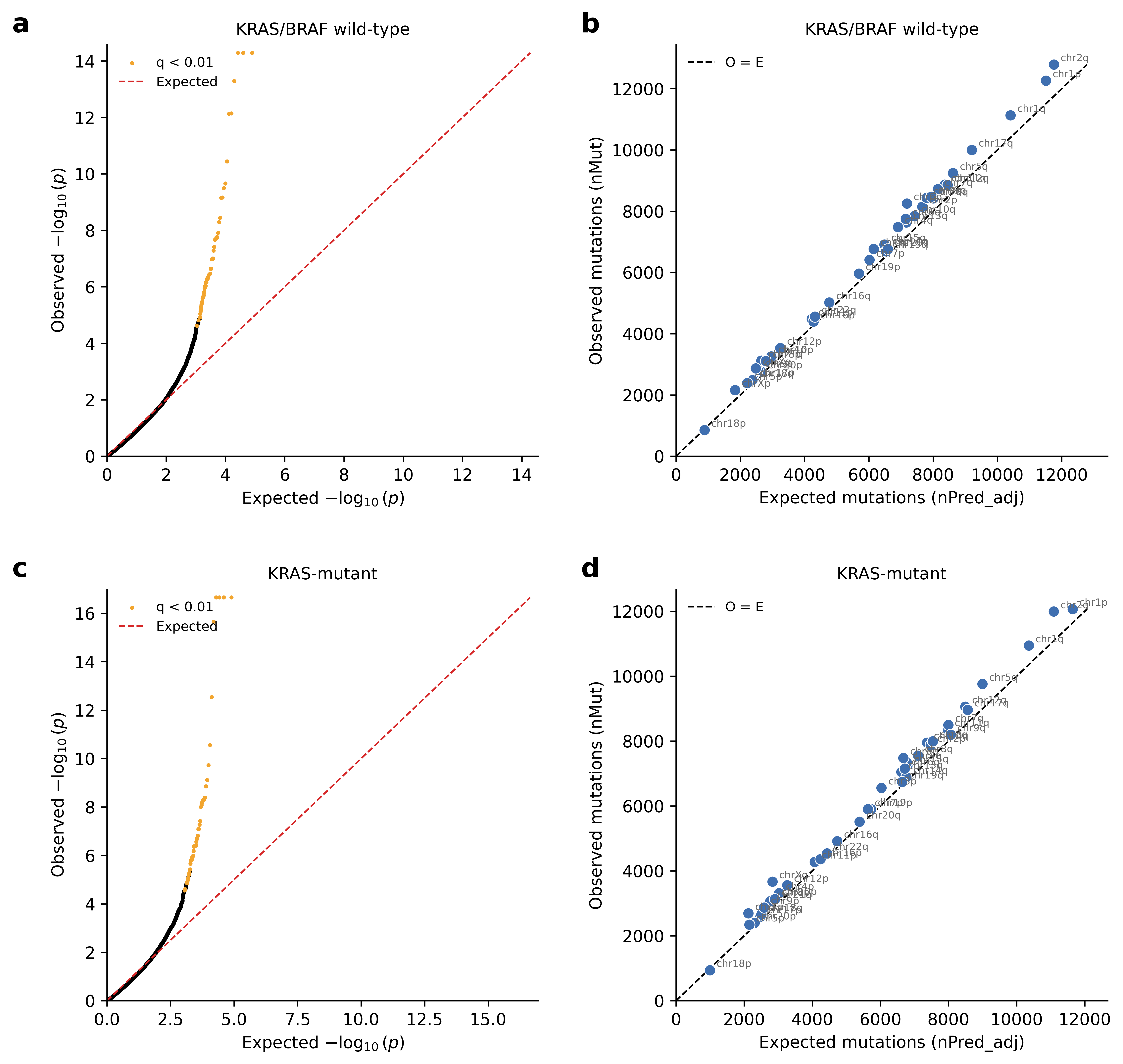

**Figure S9:** Q-Q plots and observed versus expected mutations per chromosome arm for MSS KRAS/BRAF wild-type and KRAS-mutant tumours

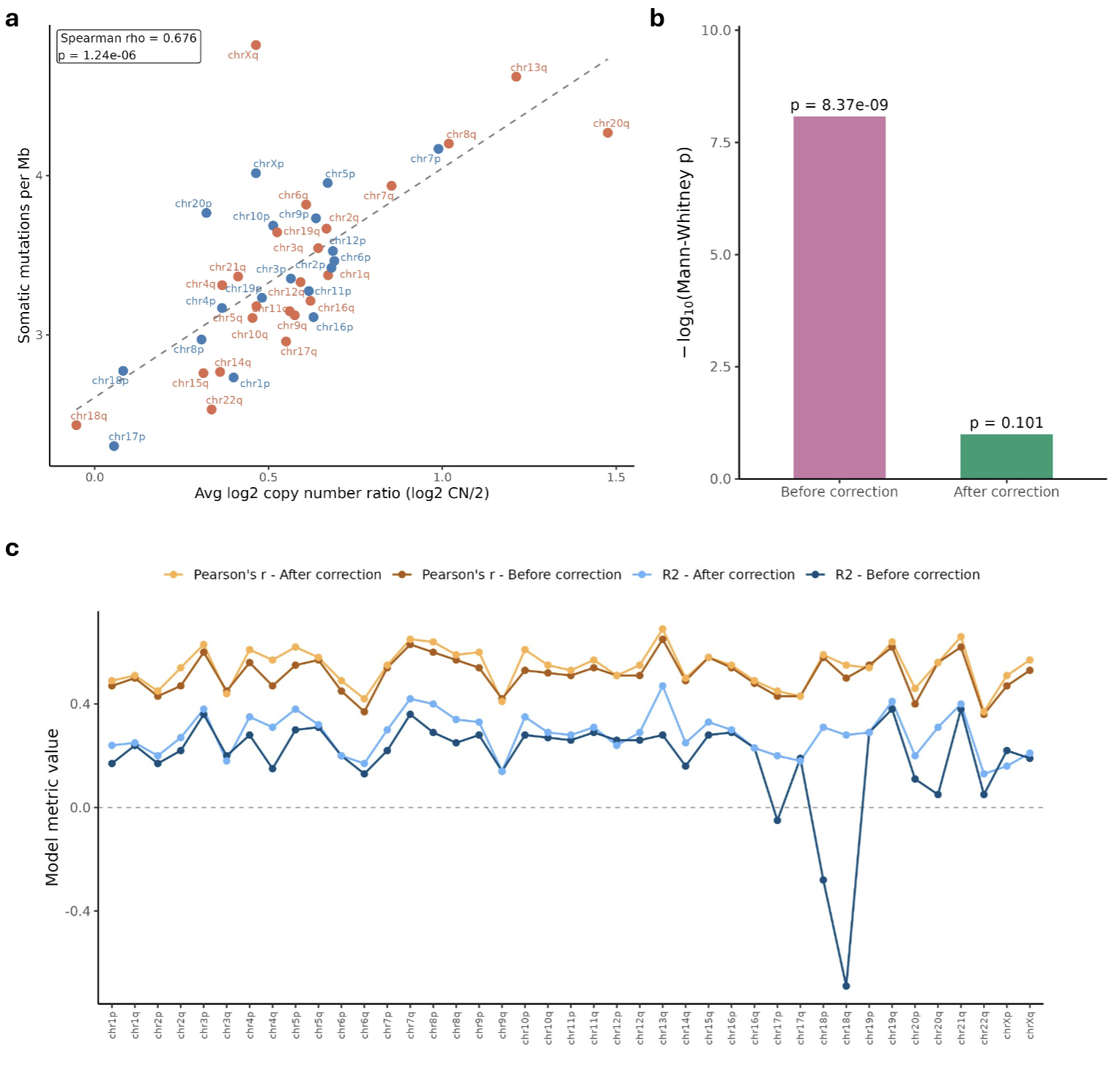
**Figure S10: Copy number and local adjustment analysis. (a)** Correlation between somatic mutation rate (mutations per Mb of cCRE sequence per sample) and mean copy number across 41 non-acrocentric chromosome arms. **(b)** Mann-Whitney U test comparing copy number between significant and non-significant cCREs, before and after local adjustment. **(c)** Leave-one-chromosome-out background mutation model performance (R^2^ and Pearson’s R) in chromosome arms, before and after local adjustment.

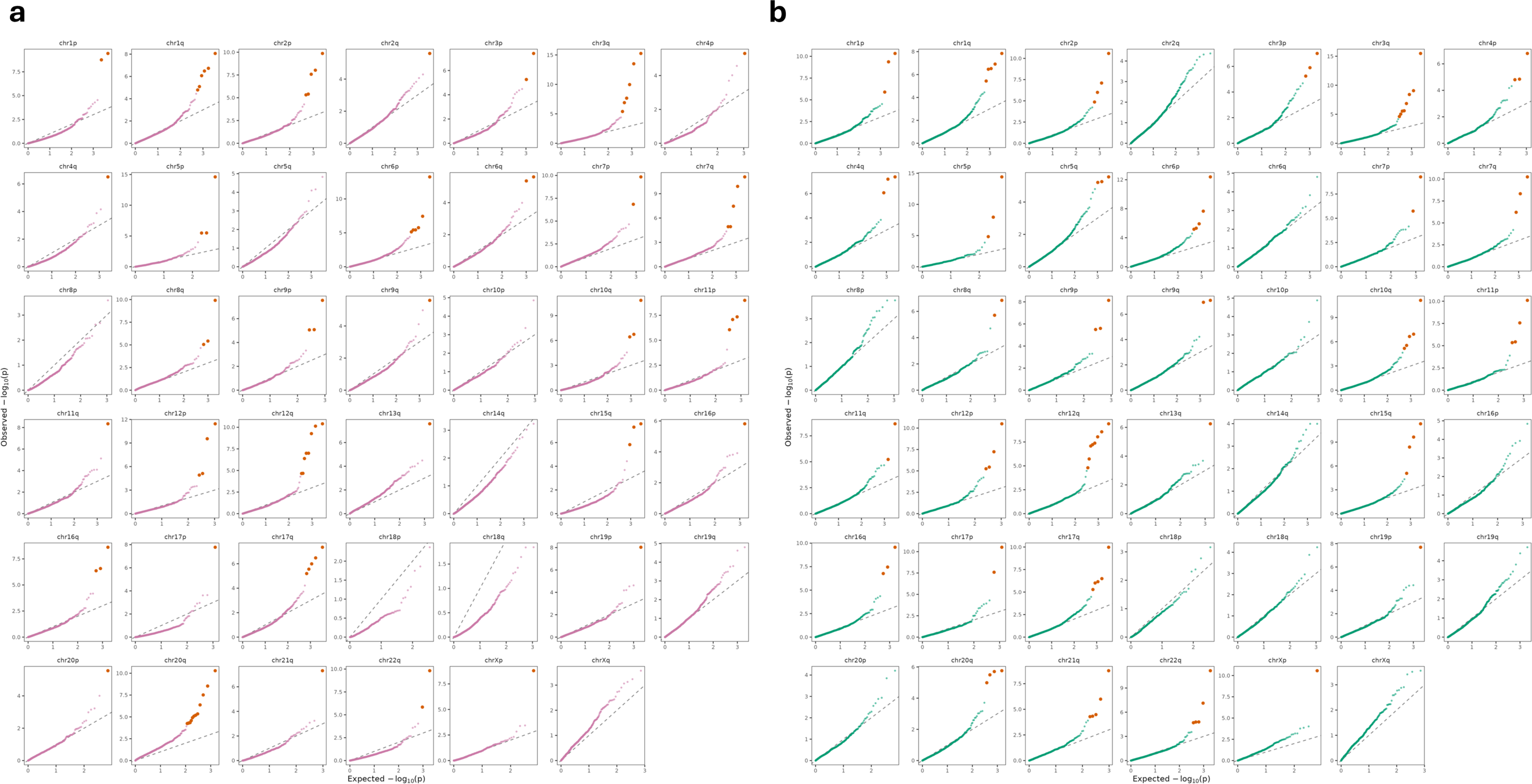

**Figure S11: Q-Q plots before and after local adjustment per chromosome arm.**

**Supplementary results**

**Supplementary result 1: Transcription factor binding disruption and chromatin contact evidence supporting tiered classification of significant cCREs**

To assess disruption to TF families, we collated strong predicted gains and losses at each recurrent position across subtypes (Tables S19-S21). In pan-MSS, strong predicted gains were observed for ETS-family TFs including at the *TERT* hotspot and several additional cCREs. Predicted gains were also observed for GLIS1/3 at 8 independent elements and for TFs with known roles in Wnt signalling^1^ (TCF7L1, LEF1) and intestinal identity^2,3^ (HNF4A, HOX/CDX-family) at other loci. Loss of binding affinity for ZNF281, an oncogenic TF in CRC with roles in EMT, migration and invasion^4^, was predicted at 11 recurrent positions across 8 independent cCREs, with strong loss of KLF-family TFs and CTCF also observed. Analysis of subtype-specific TF binding predictions showed that a majority of recurrently disrupted TFs were shared between *KRAS/BRAF* wild-type and *KRAS*-mutant tumours. A small number of subtype-specific TFs were identified including HNF4A/TCF7L1/LEF1 gains at ColoncCRE261231 in wild-type and HOX/CDX-family loss at ColoncCRE346613 (RMRP) in KRAS-mutant tumours.

Due to the limitations associated with nearest gene assignments, we also integrated chromatin loop data from colorectal tumours and matched normal colon to link candidate elements to gene promoters (TSS ± 2kb). In pan-MSS tumours, 50/111 (45.0%) significant cCREs were linked to a promoter, compared to 43/447 (9.7%) genome-wide elements (OR=7.7, *P*=3.5×10^-16^), indicating that cCRE annotation better captures regions engaged in physical regulatory contact in CRC. For a subset of elements, contacts were confirmed to their assigned nearest gene including ColoncCRE217505 (*L3MBTL1*), ColoncCRE133373 (*KIFC3*) and ColoncCRE56395 (*LMO1*). This approach also enabled the identification of candidate elements with more distal contacts including ColoncCRE154934 (*SOX9*) and confirmed contact between the intergenic dELS element ColoncCRE215289 and nearby genes (*POFUT1* and *PLAGL2*). Contacts for genome-wide bins supported these findings and enabled identification of further candidates including *KREMEN1*, linked via an independently significant bin at the *ZNRF3* locus.

Strong contacts were also observed between the three cCREs directly overlapping histone genes (ColoncCRE294905, ColoncCRE295290 and ColoncCRE295303) and other regions in the broader locus. One of these cCREs (ColoncCRE294905) was specific to *KRAS/BRAF* wild-type tumours and overlapped an enhancer-promoter loop independently reported to have weaker contact in tumour compared to normal colon with a concordant reduction in gene expression^5^.

**Supplementary result 2: Local adjustment corrects for copy number driven significance and improves model performance**

Copy number is known to vary across the genome in CRC^6^ and we found significant correlation between somatic mutation rate and mean copy number across chromosome arms (Spearman’s rho = 0.68; *P* = 1.24×10^-6^; Fig. S10a). We therefore reasoned that copy number and other potential local confounders could artificially inflate significance in DriverPower tests and implemented a local adjustment step during inference. Comparison between tests with and without local adjustment showed that copy number was higher in significant cCREs (*q* < 0.01) compared to non-significant cCREs (median 3.115 vs 2.978; Mann-Whitney *P* = 8.4×10^-9^). After applying local adjustment (±0.5 Mb), no significant difference was found between significant and non-significant bins in DriverPower tests (median 3.060 vs 2.978; Mann-Whitney *P* = 0.101; Fig. S10b). In addition, cCREs that lost significance after local adjustment (n=22) had elevated copy number (3.795) relative to the cohort median (2.978), suggesting that significance in these elements was likely driven by copy number rather than positive selection. To assess whether local adjustment also improved overall model performance, we compared model metrics (R^2^ and Pearson’s R) before and after adjustment was applied. R^2^ improved in 33/41 chromosome arms (Wilcoxon *P* = 1.54×10^-6^) and Pearson’s R in 34/41 arms (Wilcoxon *P* = 2.27×10^-7^) with the largest improvement observed in arms with the poorest initial model fit (e.g., chr18q; Fig. S10c). Quantile-quantile plots of the observed versus expected p-values for each chromosome arm, before and after the local adjustment are shown in Figs. S11a and S11b.

**Supplementary methods**

**Supplementary method 1: Local adjustment and copy number analysis**

Battenberg copy number segment files were obtained from MSS nHM samples (n=752) in the Mutographs cohort and intersected with cCREs to derive the average total copy number per element. Where no overlapping segment was identified, cCREs were assigned a diploid default value of 2. DriverPower was then run for each chromosome arm with and without the local adjustment step (see Methods, DriverPower inference), using the same BMR models and input mutations. Copy number was compared between the resulting significant cCREs (*q* < 0.01) and non-significant cCREs using the two-sided Mann-Whitney U test. Spearman’s rank correlation was used to assess the relationship between copy number and somatic mutation rate in cCREs (mutations per Mb per sample), and separately to assess the relationship between copy number and DriverPower *q* values.
